# Proactive neural motor-goal representations in a sequential action selection task

**DOI:** 10.64898/2026.12.18.775135

**Authors:** Lukas K. Amann, Laura Hansmeyer, Ece Idil, Michael Fauth, Alexander Gail

**Author notes:** These authors contributed equally: Lukas K. Amann and Laura Hansmeyer. **Corresponding author**: Alexander Gail.

## Abstract

Goal-directed behavior requires planning of action sequences, including proactively preparing for uncertain future situations. We asked whether the parietal reach region (PRR) and the dorsal premotor cortex (PMd) in rhesus monkeys show planning activity not only for known action sequences, but also for uncertain subsequent actions, when physically unconstrained monkeys performed a memory-guided double-step action selection task. In the certain condition, information about the unambiguous second reach was available while planning the first reach, allowing sequence planning. In uncertain trials, two reach goals remained possible until the end of the first reach, encouraging proactive planning. Our results show that first- and second-reach plans occupied independent neural dimensions in both brain areas. When an animal employed a proactive strategy to prepare for the uncertain second reach, neural states reflected consideration of both potential targets before the end of the first reach. Together, our findings indicate that primate frontoparietal cortices support planning not only of known subsequent actions, but also of uncertain upcoming choices, a capacity well suited to support proactive behavior.

**Teaser:** Neural dynamics in premotor and parietal cortex reflect planning of certain and uncertain future steps in an action sequence

## Introduction

Behavioral goals often require a sequence of actions to achieve them. If we know all required subsequent actions in advance, we can prepare for them ahead of time, a capacity referred to as action sequence planning. Neural activity indicative of a pending subsequent action prior to finishing the current action has been demonstrated in primate motor planning areas (Lu and Ashe, 2005; Baldauf et al., 2008; Pesaran et al., 2008; Shanechi et al., 2012; Zimnik and Churchland, 2021; Wang et al., 2024). But what if potential subsequent actions in a sequence are only partially, not yet fully specified? We might know that some actions will possibly become relevant while others can be ruled out. Preparing future uncertain options ahead of time, i.e., before they are imminent, is a case of proactive planning. Here, we ask how primates proactively prepare for possible alternatives in an action sequence. Frontoparietal brain areas in monkeys are already known to reflect immediately pending potential next actions in ambiguous choice situations (Cisek and Kalaska, 2005; Klaes et al., 2011; Thura et al., 2022). Yet, the neural basis of *proactively* planning subsequent *potential* actions is unknown. We tested the hypothesis that both subsequent known and subsequent potential action goals are represented in the frontoparietal reach network of rhesus macaques during a double-step action selection task.

Proactivity refers to our ability to prepare for potential future (“what if?”) situations and is an advanced cognitive capacity. Proactive cognitive control maintains goal-relevant information in working memory to prepare for an expected future demand (Mäki-Marttunen et al., 2019). This could be, for example, an anticipated choice that becomes available only after accomplishing a preceding action, like opening a cabinet to gain access to multiple different shelves, or foraging a terrain with multiple food patches. Such proactive planning differs from sequence planning, for which all components of the upcoming sequence are unambiguously known and plannable. Certain forms of proactive planning, like anticipatory movement planning that is necessary to react quickly in situations with time pressure, have been shown to develop with age. They improve until late childhood (Thibaut and Toussaint, 2010; Weigelt and Schack, 2010; Stöckel et al., 2012) and start declining around age 70 (Wunsch et al., 2017). The neural basis of proactive planning, especially when considering a future choice, is yet unknown (Kwashie et al., 2023).

The frontoparietal reach network in primates seems well-suited for proactive planning of uncertain subsequent choices, because sensorimotor areas involved in action sequence planning and decision-making overlap. The functional relevance of sequence planning signals (Tanji and Shima, 1994) has been demonstrated with inactivation studies not only for medial supplementary motor areas SMA and pre-SMA (Shima and Tanji, 1998), but also for dorsal premotor area PMd (Ohbayashi et al., 2016). The frontoparietal network - here we focus on the dorsal premotor cortex (PMd) and the parietal reach region (PRR) in the context of reach movements - is well known to support planning and control of visually guided single-step reaches (Riehle and Requin, 1989; Snyder et al., 1997; Moran and Schwartz, 1999; Crammond and Kalaska, 2000; Buneo et al., 2002; Cisek and Kalaska, 2005; Gail and Andersen, 2006; Pesaran et al., 2006; Gail et al., 2009; Westendorff et al., 2010; Cui and Andersen, 2011; Klaes et al., 2011). These areas also show signals related to the planning of action sequences consisting of a reach towards one correct reach target per component action (Baldauf et al., 2008; Shanechi et al., 2012; Zimnik and Churchland, 2021) and are more strongly interconnected when monkeys choose sequences freely (Pesaran et al., 2008). At the same time, in single-step action selection tasks, PMd and PRR have been shown to co-encode two immediately pending potential motor goals until the correct target is revealed (Cisek and Kalaska, 2005; Klaes et al., 2011). This combination of planning signals for sequential actions and potential motor goals in choice situations appears to be highly suited to integrate the cognitive processes necessary for proactive planning. Specifically, it may support the type of proactive behavior needed to prepare for a subsequent choice that only becomes resolved after accomplishing a preceding action. Importantly, proactive planning in this context refers to the representation of future action goals in working memory while engaging with the current action. This differs from motor preparation, which refers to a process in which the initial condition of a dynamical system is set to produce a certain muscle movement, as described by the dynamical systems framework (Shenoy et al., 2013).

Two monkeys performed a memory-guided double-step action selection task in which they selected one of two possible reach targets at each step of the sequence (Fig. 1). The target for the second reach was instructed at the start of the trial (certain trials), allowing sequence planning, or was revealed after completing the first reach (uncertain trials), allowing proactive planning prior to finishing the first reach. In the certain condition, we tested if PMd and PRR would reflect the planned sequence, i.e., including the spatial parameters of the second reach prior to finishing the first reach, or if these two reach plans would occur only consecutively. In the uncertain condition, we further tested if neural activity would reflect proactive planning of a subsequent undecided choice or only reactive planning of the immediately pending fully specified movement (Fig. 1C). We found neural signatures of both sequence and proactive planning in both brain regions, if a monkey employed the respective strategy, suggesting that the frontoparietal network supports the representation of yet uncertain action sequences.

**Figure 1:**
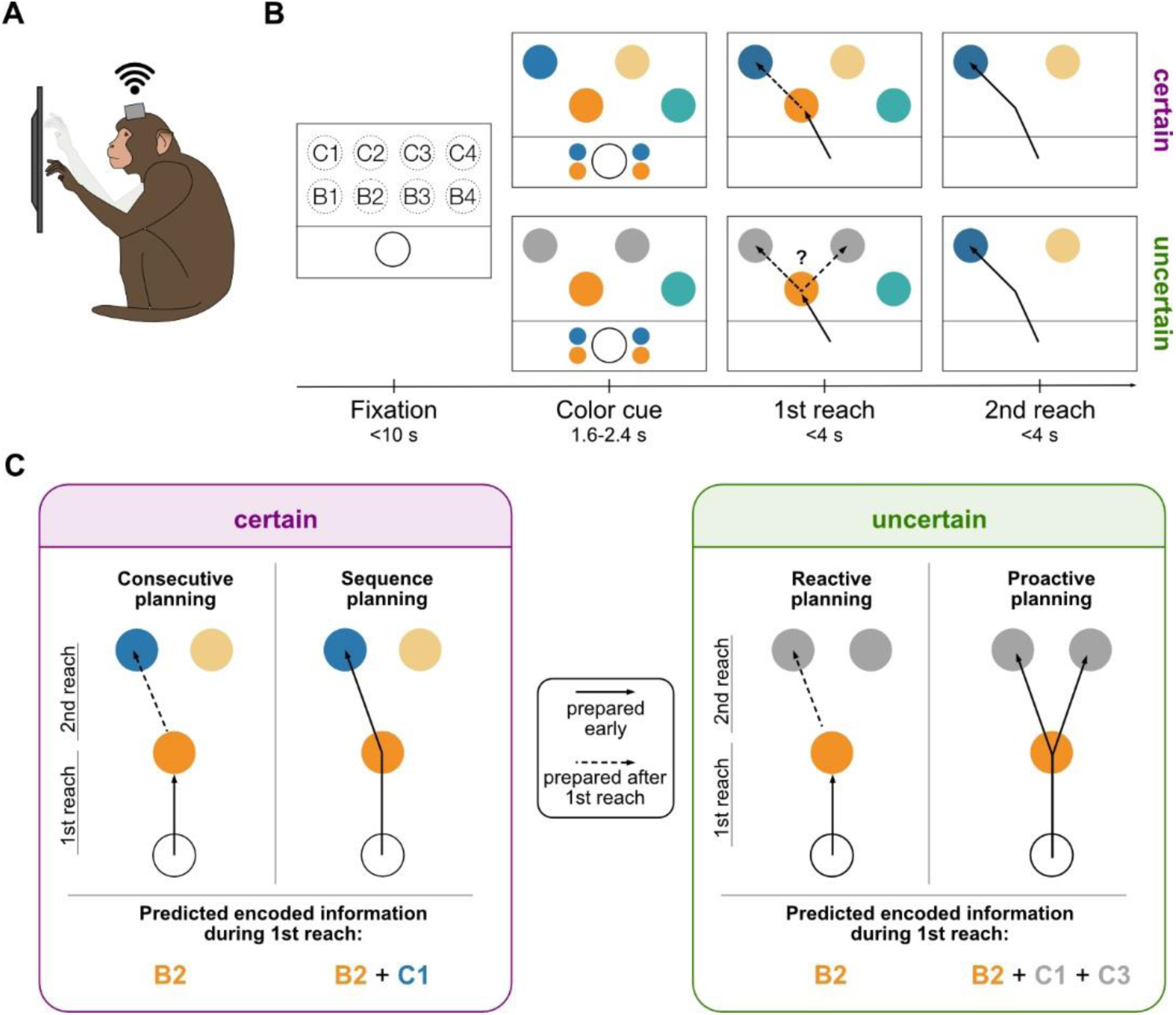
Experimental setup and task design. **A.** Monkeys performed reaches on a vertical touch screen unconstrained in their home enclosure. Neural activity was recorded wirelessly**. B**. Memory-guided double-step action selection task. The first reach started from the start button at the bottom-center of the screen and the second started from the endpoint of the first reach. Each reach aimed at one of four horizontally aligned possible positions (first reach: B1-B4; second reach: C1-C4). In each trial, the targets for both reaches were shown together with a distractor each in the same row, requiring the animals to select among two options (double-step action selection). Target/distractor pairs appeared at random horizontal positions with position-independent unique colors. Brief color cues next to the start button at trial onset indicated the correct targets. In the certain condition, target and distractor locations for both reaches were known from the beginning of the trial; in the uncertain condition they were only revealed after the first reach. The start button disappearance served as the go cue. The color cues disappeared together with the start button (monkey K) or shortly (250 ms) after the go cue (monkey L). Thus, while the 2×2 options remained visible throughout the trial, the cue-based sequential target selection was memory-guided in both conditions. **C.** Alternative hypotheses about planning subsequent actions in a sequence and their predicted neural representations. In the certain condition, consecutive planning predicts planning of only the first reach target (B2 as shown in the example in B) before onset of the first movement (solid arrow), while the second movement is planned only after completion of the first reach (dashed arrow). Consequently, neural activity would be expected to encode only B-target information during the first reach. In contrast, sequence planning predicts that both movements are planned before the end of the first movement, resulting in concurrent encoding of B- and C-target information. In the uncertain condition, reactive planning predicts preparation of only the known movement and subsequently the second movement once uncertainty is resolved. During proactive planning, potential movements are prepared resulting in encoded information about both candidate C-targets.

## Results

We trained two monkeys (K and L) to perform a memory-guided double-step action selection task in their home enclosure (Hansmeyer et al., 2023), where we combined the behavioral recordings with wireless neurophysiological recordings and head-free eye-tracking (Fig. 1A). In each trial, the monkeys had to perform two consecutive upward reaches on a vertical touch screen. The first reach started from a start button located at the bottom center of the screen; the second reach began from the endpoint of the first (Fig. 1B). Each reach aimed at one of four horizontally aligned locations (first reach: B1–B4; second reach: C1–C4). In every trial, the target for each of the two reaches was shown alongside a distractor in the same row (e.g., B2&B4 and C1&C3), requiring the monkeys to select twice between two visually presented options (double-step action selection). At each level (B and C), the target and the distractor appeared at random positions from trial to trial. Target versus distractor were identifiable by unique colors. The two correct target colors (for the B and C level, respectively) were indicated to the monkey only briefly at the start of the trial by two different color cues next to the start button. This means, the animal had to memorize the correct sequence of colors or the associated spatial reach goals.

Trials were divided into two conditions (Fig. 1B): In the certain condition, target and distractor colors for both reaches were specified before initiating the first reach. This allowed the animals to identify both the B- and the C-target location and plan the entire action sequence in advance (sequence planning; Fig. 1C). In the uncertain condition, only the B target and distractor at the B level were specified before starting the first reach. This was achieved by first showing the C-level pair of potential targets (target & distractor) in neutral gray. Their color, and hence the location of the second target was revealed only after the monkey completed the first reach. Thus, while the target location for the second reach remained uncertain during the initial cue period, the choice of potential targets was narrowed from four locations to two. Uncertain trials allowed monkeys to plan the immediately pending first reach and proactively prepare for the choice between the two subsequent options (proactive planning).

At the neural level, both PMd and PRR are known to encode a planned immediately pending movement. Beyond this, different cognitive strategies for planning a sequence predict different neural encoding of the second reach at the time prior to finishing the first reach, provided the brain areas contribute to action sequence planning and/or proactive planning, which we tested here (Fig. 1C). In the certain condition, we expected to find neural signatures of the planned second reach before the end of the first reach if the animal planned the full action sequence (sequence planning). Instead, an animal could memorize the color sequence without translating it into an action sequence right away and translate the colors into reach goals only consecutively (consecutive planning). In the case of consecutive planning, we would expect the neural signatures of the second reach to be absent. The same is true if a brain area only cared about immediately pending movements, not subsequent movements. In the uncertain condition, we would expect to find neural signatures of the two subsequent potential motor goals before the end of the first reach if the animal proactively prepared for the subsequent choice (proactive planning). If an animal instead waited for the second target to be revealed before planning the second reach (reactive planning), or if a brain area only cared about fully specified movements, we would not expect to see early signatures of the possible second reach options.

### The certain condition results in shorter reaction and movement times

Both monkeys show significant gains in reaction and movement times for the first and the second reach in the certain compared to the uncertain condition (Fig. 2). Reaction times for the second reach were significantly shorter in the certain compared to uncertain condition in both monkeys (two-sided paired t-test, monkey K: t_(9)_ = -23.0, CI = [-197.6, -162.2], p = 2.64e-09; monkey L: t_(16)_ = -12.2, CI = [-146.9, -103.5], p = 1.59e-09). Reaction times for the first reach were also significantly shorter in both monkeys (monkey K: t_(9)_ = -5.49, CI = [-13.38, -5.58], p = 3.81e-04; monkey L: t_(16)_ = -6.11, CI = [-57.91, -28.07], p = 1.51e-05). The effect size for the first reach was around 10 ms (K) and 45ms (L), hence much smaller than the approximately 180 ms (K) and 120 ms (L) for the second reach. Additionally, movement times for the first reach (monkey K: t_(9)_ = -10.7, CI = [-21.46, -14.00], p = 1.96e-06; monkey L: t_(16)_ = -2.96, CI = [-11.41, -1.89], p = 0.009) and the second reach (monkey K: t_(9)_ = -8.99, CI = [-63.85, -38.17], p = 8.62e-06; monkey L: t_(16)_ = -5.09, CI = [-59.85, -24.64], p = 1.10e-04) were faster in the certain compared to the uncertain condition, again with smaller effect sizes for the first compared to the second reach (Fig. 2B).

**Figure 2:**
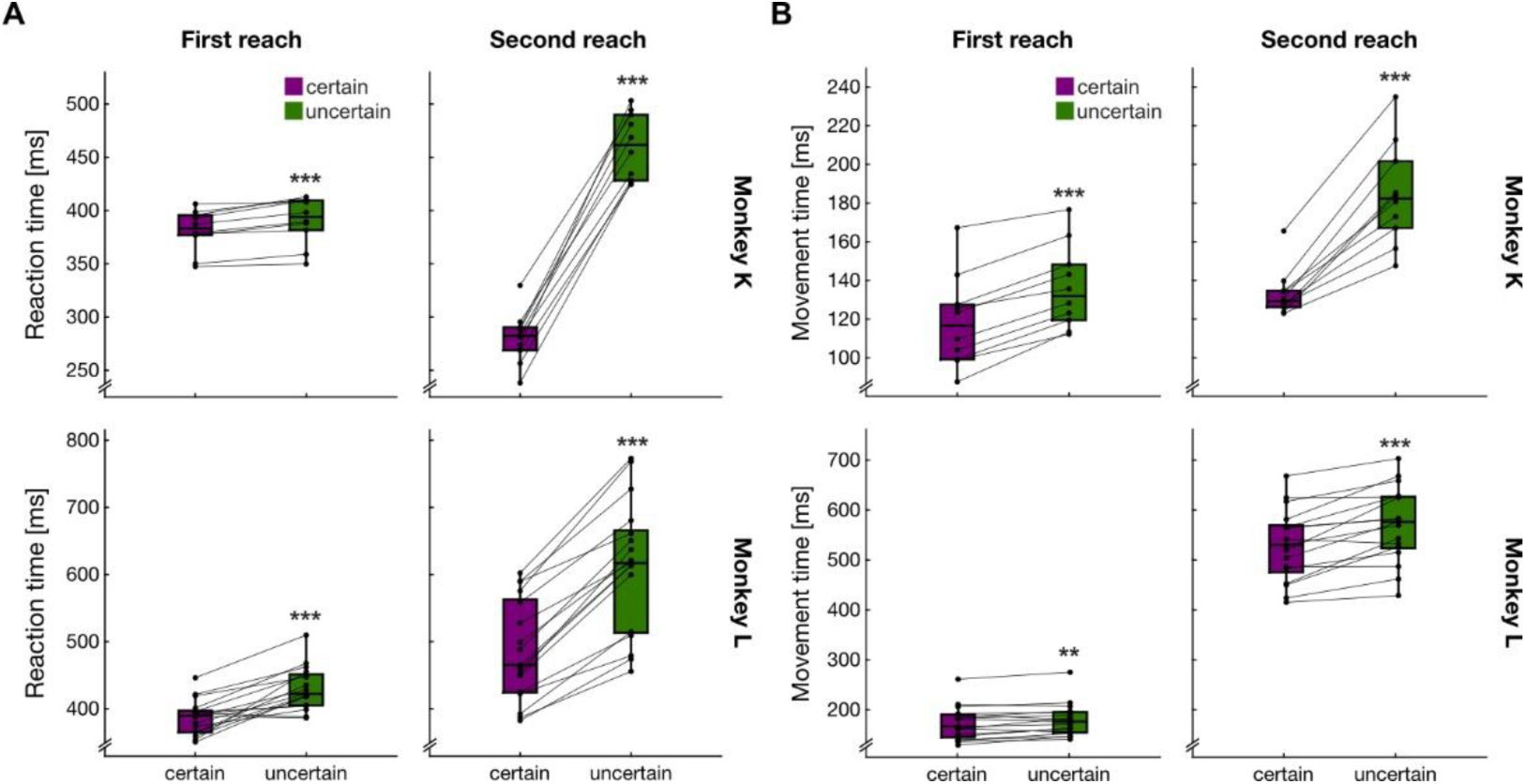
Reaction and movement times. **A.** Mean reaction times for the first (left) and second reach (right) across sessions during certain (purple) and uncertain trials (green) for monkey K (top row; N = 10) and L (bottom row; N = 17). Box plots indicate median and first and third quartiles across sessions. Black dots and lines indicate session pairs. **B.** Same as in **A.** but for movement times. *p<0.05, **p<0.01, ***p<0.001 for two-sided paired t-tests.

Since the first reach followed an instructed delay period (1600-2400ms), we attribute the slower reaction and movement times for the first reach in the uncertain condition to a general hesitance or reduced motivation, not to visual latencies or cognitive load early in the trial. Regarding second reach, monkey K and L differed. In monkey K, the reaction time difference corresponds to about 40% reduction (approx. -180ms relative to 460ms), in monkey L to about 20% (approx. -120/620). Also, monkey L not only showed overall slower reaction times for the second reach but also very slow movements in both conditions (about 550-600ms) compared to monkey K (130-180ms). Such slow reactions and movements for a short distance reach suggests that monkey L postponed substantial cognitive load to the time during the second reach even in the certain condition.

Together with the poorer hit rate (see Methods), this reaction pattern is why we consider it likely that monkey L employed a consecutive/reactive planning strategy by translating the memorized color sequence into an actual movement plan for the second reach only after the first reach, irrespective of the possibility to plan ahead in certain condition. Such strategy of memorizing the color sequence also fits the observation that animal L needed a longer presentation time of the color cues to perform the task.

### Second reach target is encoded earlier in certain than in uncertain trials

If the animals indeed planned the known second movement before completing the first during certain trials, as suggested by the behavioral data at least in monkey K, we would expect spatial parameters of the second reach to be reflected in the neural activity prior to the end of the first reach for brain areas capable of action sequence planning. Here, we tested for such neural signatures in PMd and PRR. We wirelessly recorded single and multi-unit neural activity from chronically implanted arrays in both monkeys (Hansmeyer et al., 2023; see Methods for details and Fig. 3A for implantation sites). On average across sessions, we included 28 ± 8 (mean ± std) units from PMd and 32 ± 5 units from PRR of monkey K. Of monkey L, we included 38 ± 16 units from PMd and 44 ± 14 units from PRR (see Supplementary Table S1 for summary).

**Figure 3:**
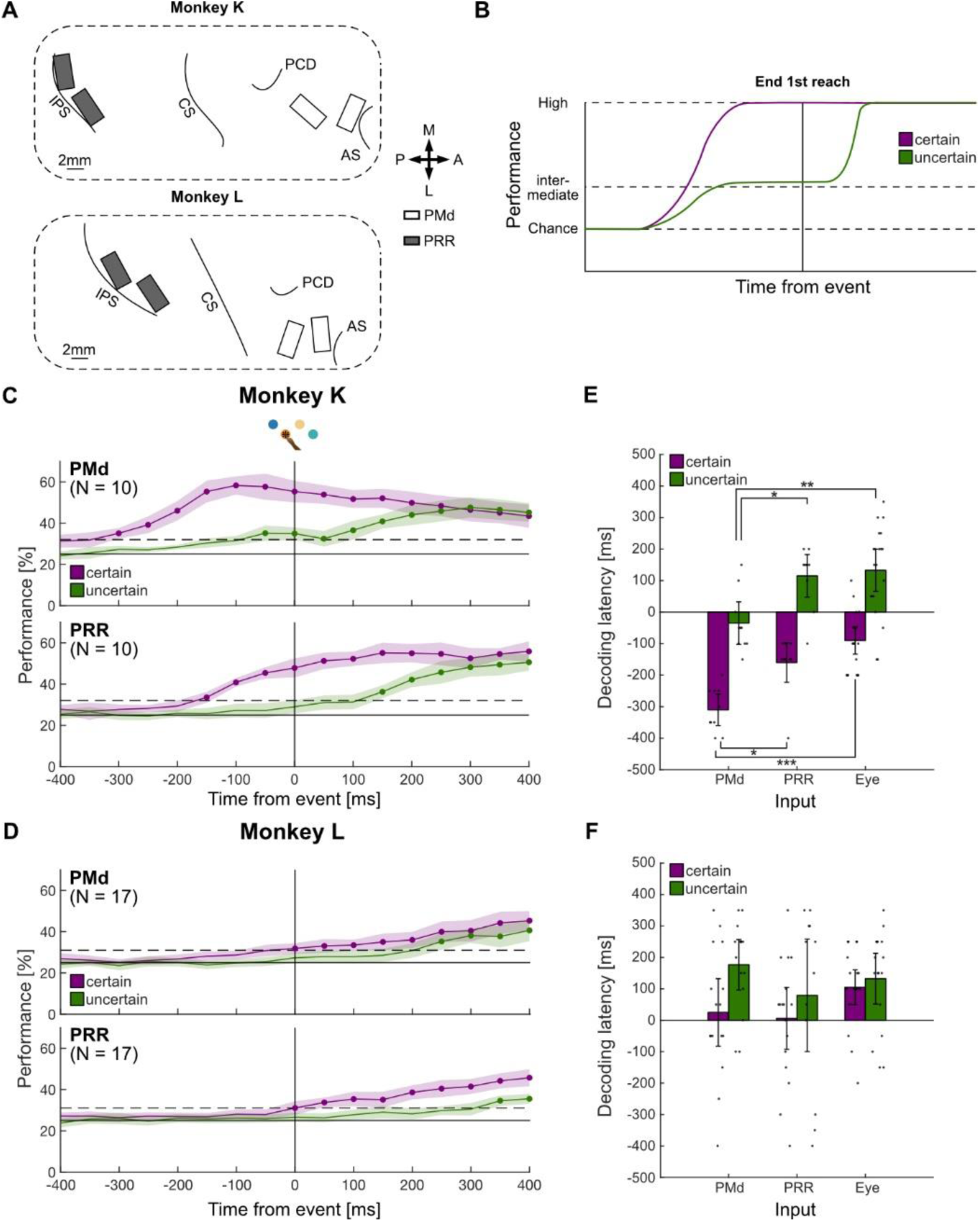
Decoding of second target location aligned to end of first reach. **A**: Two microelectrode arrays were implanted in each area. PRR: parietal reach region (electrode length: 1.5–7.1 mm), PMd: dorsal premotor cortex (mostly rostral; 1.5–4.5 mm). IPS: intraparietal sulcus, AS: arcuate sulcus, CS: central sulcus, PCD: precentral dimple. **B.** Hypothetical decoding performance of the second reach target around the end of the first reach for certain (purple) and uncertain condition (green). **C**. Decoding performance of SVM decoders trained on spikes of 200 ms time intervals shifted by 50 ms for certain (purple) and uncertain (green) trials from PMd (top row) and PRR (bottom row) of monkey K. Performance was computed for each session and trial type independently using 20-fold cross-validation. Performance was then averaged across folds for each session. Shaded areas indicate 95% confidence intervals across sessions. Purple and green dots indicate a significantly higher performance than chance for decoding in certain and uncertain trials. Significance thresholds (dashed lines) were computed from permutation tests. Horizontal solid lines indicate chance level. Vertical lines mark end of first reach. **D**. Same as **C.** but for monkey L. **E**. Decoding latencies of second reach target for monkey K relative to end of first reach. Latencies are analyzed and compared separately with gaze for each of the two brain areas (PMd, PRR) and during certain (purple) and uncertain trials (green). Error bars indicate 95% confidence intervals across sessions. *p<0.05, **p<0.01, ***p<0.001 for two-sided post-hoc tests after significant two-factor ANOVA results (PRR, PMd: N = 10 sessions, eye: N = 20 folds). **F**. Same as **E.** but for monkey L (PRR, PMd: N = 17 sessions, eye: N = 20 folds).

As a first neural measure, we quantified how well the second reach target could be predicted from neural activity (Fig. 3B-D). In certain trials with sequence planning, this should be possible with high performance before the end of the first reach. In uncertain trials with proactive planning, this should be possible with medium performance (uncertainty about 2-out-of-4 possible targets). Without sequence or proactive planning, decoding should be at chance level. We trained a separate support vector machine (SVM) decoder for each animal, brain area, session, and trial type to decode the second reach target. We analyzed decoding performance with sliding windows (200 ms duration, 50 ms shift; see Methods) aligned to the end of the first reach (-500 to +500 ms). In the certain condition, the second reach target can already be decoded around 300 ms before the end of the first reach in PMd and about 150 ms in PRR in monkey K (Fig. 3C). In the uncertain condition, the increase in decoding performance that reaches similarly high performance levels as in the certain condition occurred only after the end of the first reach, i.e., once the identities of target and distractor were revealed in this condition. Supporting these findings, we found single neurons in PMd and PRR in both monkeys that showed earlier separation of firing rates dependent on the location of the second target in certain compared to uncertain trials (Supplementary Fig. S1).

In monkey L (Fig. 3D), the decoding performance for the second target tended to also increase earlier in the certain compared to the uncertain condition, consistent with the pattern observed in monkey K. Unlike in monkey K, the increase in decoding performance in the certain condition starts later, occurring only at or after the end of the first reach, and at comparable latencies in PMd and PRR. The decoding performance for uncertain trials has a comparable timeline in both animals.

Together, these findings suggest that PMd and PRR both reflect sequence planning activity. The absence of early sequence planning signals in either brain area of monkey L fits the assumption that monkey L even in the certain condition did not plan the sequence of actions associated with the memorized color sequence, as suggested by its deviating training success and behavioral performance, but rather adopted a consecutive planning strategy (see Methods and below for Discussion). Since at least the color sequence had to be memorized to solve the task, the lack of early decodability of the second target in monkey L further suggests that the color sequence per se is not encoded in these sensorimotor areas, but memorized sequences only reflect in PMd and PRR activity once translated into spatial motor goals. Further, given that both animals experienced the same visuospatial patterns of target stimuli lasting throughout the memory period, the late decodability of the second target in monkey L makes it very unlikely that encoding of the second target before the end of the first reach (as observed in monkey K) is explained by visual encoding of the spatial stimuli.

### Encoding of second reach target is not explained by gaze shifts

In the physically unconstrained home cage setting, we did not require the monkeys to maintain eye fixation during any trial epoch. Therefore, we considered whether gaze behavior could explain the observed neural decoding. Reach planning activity in frontoparietal areas is known to be influenced by gaze direction when animals are trained to perform reaches under maintained ocular fixation (Buneo et al., 2002; Pesaran et al., 2006; Batista et al., 2007). Therefore, we analyzed video recordings of the monkey’s faces during task execution to assess if the spatial selectivity in neural planning activity could be explained by different directions of gaze. Using markerless motion capture (see Methods and Supplementary Fig. S2), we tracked head and eye positions and trained SVM decoders based on these features, similar to the neural decoder (200 ms time window duration, 50 ms shift, aligned to the end of the first reach, from -300 to +500 ms). We then compared decoding latencies defined as the earliest time point at which decoding performance exceeds chance level (Fig. 3E,F).

We used a two-way ANOVA to test the effects of three different SVM inputs (PMd, PRR, eye) and two different trial types (certain, uncertain) on the decoding latencies. We observed a main effect of both factors in monkey K (F(2,74) = 22.8, p = 1.93e-08; F(1,74) = 107.3; p = 4.72e-16; respectively). Post-hoc tests showed that eye position predicted the location of the second reach target significantly later than PMd in both the certain and uncertain conditions (see Supplementary Table S2 for all pairwise comparisons). A main effect of trial type was also observed for monkey L (F(1,91) = 5.03, p = 0.03), however, post hoc tests did not reach significance after correction for multiple comparisons, suggesting that the effect may be distributed across decoder inputs rather than driven by a single pairwise contrast (Fig. 3F). Given that eye position data is indicating the reach target positions later than neural activity in monkey K, we consider it unlikely that gaze behavior could possibly explain the early emergence of second-target information in the neural signal.

### Neural states for the first and second reach target separate along independent dimensions

While the decoding results show that information about the second target is present in the neural signal, they do not reveal how this information is encoded. To investigate this, we analyzed population activity in neural state space using demixed principal component analysis (dPCA) on the soft-normalized spike densities from trials of the certain condition (Fig. 4A). The dPCA identified components capturing variance related to the location of the first (B level) and second (C level) targets, respectively. The first 10 demixed principal components (dPCs) captured 87.6% (81.9%) of the variance in PMd and 86.0% (84.5%) in PRR on average across sessions and trial epochs in monkey K (monkey L). From these 10 dimensions, we extracted the first B target and C target related components and referred to them as B or C target axis, respectively (Fig. 4B). Projecting neural activity in the certain trials onto those axes, we found systematic separation of neural states according to the 16 possible action sequences (Fig. 4C). Particularly, the spread and location along the B-target axis was invariant to the C-level target, and vice versa, suggesting a strong separation of first and second reach encoding along the different dimensions. Correspondingly, our neural data is best explained by the combination of endpoints for the first and second reach, not by the reach direction, as confusion analyses of the classifiers for reach direction in comparison to reach endpoints show (Supplementary Fig. S3).

**Figure 4:**
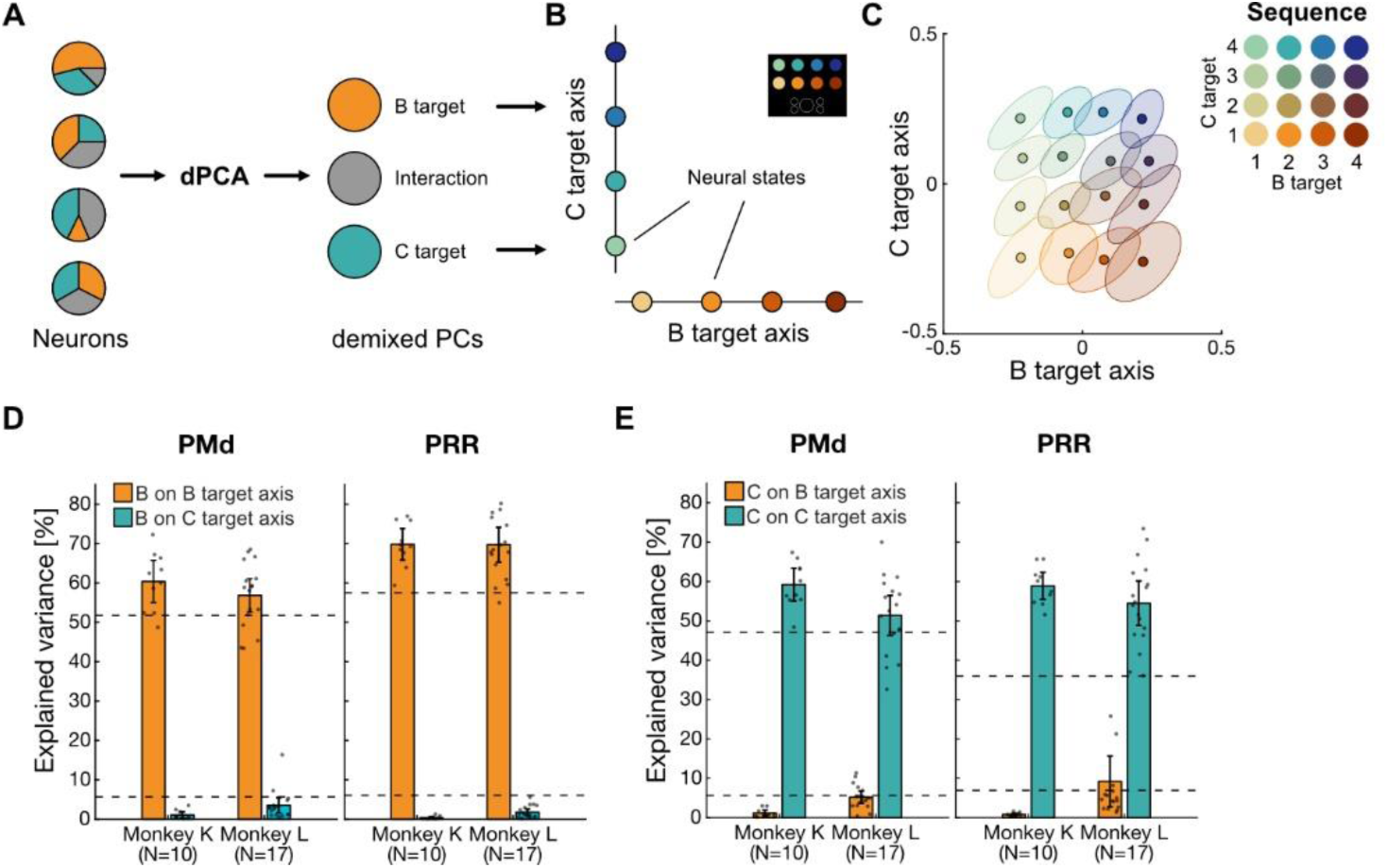
Neural state space analyses during certain trials. **A.** dPCA workflow. We used demixed principal component analysis (dPCA) to find dimensions capturing variance related to B and C targets and their interaction. **B.** Neural state space. We selected the first dPC capturing variance related to B targets (B target axis) and the first dPC related to C targets (C target axis) to project neural states onto these axes. **C.** Projections of neural activity onto B and C target axes. Dots are the time- and trial-averaged neural states from PRR of one example session of monkey K at the start of the second reach. Ellipses indicate 95% confidence intervals around means. Colors encode movement sequence (4×4 possible combinations of B and C targets). **D**. Explained B target variance by B (orange) and C (teal) target axes for PMd (left) and PRR (right) for both monkeys. Bar plots represent session means, small black dots indicate individual sessions. Error bars show 95% confidence intervals across sessions. Dotted lines indicate the upper and lower bound of a null distribution generated by projecting neural data onto random axes. **E.** Same as **D.** but for explained C target variance.

Unlike standard principal component analysis (PCA), dPCA allows us to identify B- and C-target-related dimensions within a common task-variable-based decomposition but does not require the extracted axes to be orthogonal. Therefore, we tested if B and C target related information is encoded along independent dimensions by comparing how much of the B target related variance was captured by the B target axis versus the C target axis in the certain condition (Fig. 4D). In both monkeys, the B target axis captured significantly more B target related variance compared to the C target axis in PMd (two-sided paired t-test, monkey K: t_(9)_ = 22.29, CI = [53.3, 65.3], p = 3.48e-04; monkey L: t_(16)_ = 21.37, CI = [48.0, 58.6], p = 3.43e-13) and PRR (monkey K: t_(9)_ = 41.5, CI = [65.7, 73.2], p = 1.38e-11; monkey L: t_(16)_ = 30.1, CI = [63.2, 72.7], p = 1.64e-13). A control analysis using random axes constrained by the data’s neural covariance (see Methods) confirmed that the variance captured by the C target axis fell at or below the lower confidence limit of this random distribution. We also found that captured C target variance was significantly greater along the C target axis than along the B target axis in PMd (Fig. 4E, monkey K: t_(9)_ = 27.4, CI = [53.2, 62.8], p = 5.54e-10; monkey L: t_(16)_ = 18.5, CI = [40.9, 51.5], p = 3.06e-12) and PRR (monkey K: t_(9)_ = 39.4, CI = [54.8, 61.4], p = 2.15e-11; monkey L: t_(16)_ = 14.11, CI = [38.5, 52.1], p = 1.90e-10).

Based on the decoding results, we expected neural states in the certain condition to separate along the C target axis before the end of the first reach, at least in monkey K. To visualize this, we projected time-resolved neural activity onto the C target axis derived from neural activity aligned to end of first reach. We then computed these neural projections aligned to start of the first reach, end of first reach, and start of second reach for the certain condition (Fig. 5A). In the certain condition, neural states clearly separated along C target axis before the start of the first reach in PMd and slightly later in PRR for monkey K. Aligning with the decoding results, monkey L showed separation along C target axis only after the end of the first reach in the certain condition (Supplementary Fig. S4). As complementary analysis, projections onto the B target axis confirmed that neural states separated according to B-target position before the start of the first reach in both areas and both monkeys (Supplementary Fig. S5).

**Figure 5:**
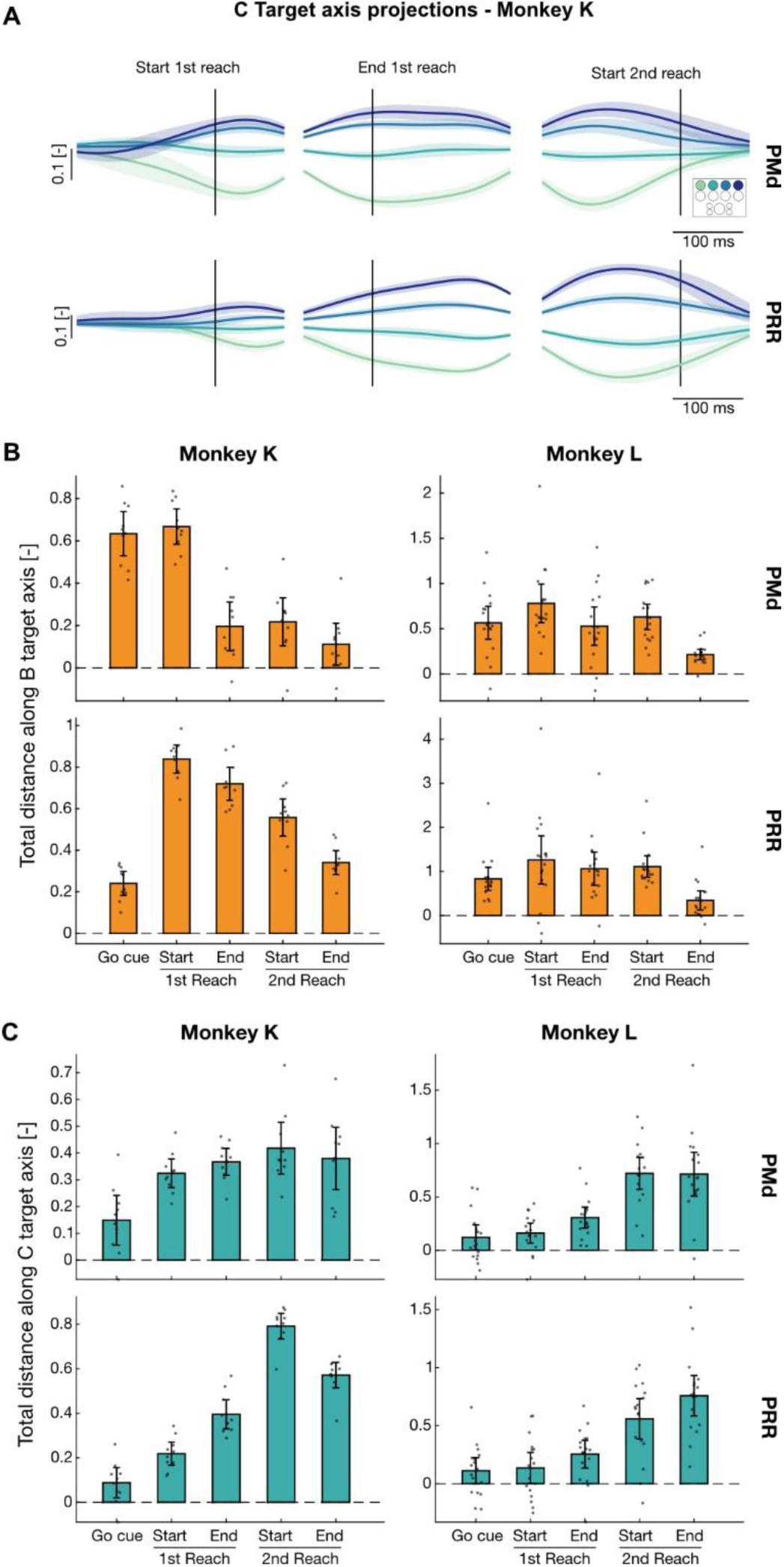
Separation of neural states along target axes during different trial epochs in certain trials. **A.** Neural trajectories along C target axis in certain condition for PMd (top row) and PRR (bottom row) in monkey K (see supplementary figure S4 for monkey L). Vertical lines mark event of alignment. Color indicates different C target positions. Shaded areas represent 95% confidence intervals for the average across sessions (N = 10). **B.** Total difference between neural states for different B targets along B target axis in PMd (top row) and PRR (bottom row) of monkey K (left; N = 10) and monkey L (right; N = 17). For each session and trial epoch, we subtracted projections onto B target axes averaged for the four possible B targets according to the spatial layout of B targets in physical space. Large values suggest higher degree of separation while negative values indicate reversed order of neural states. Bar plots represent session means; small black dots indicate individual sessions. Error bars depict 95% confidence intervals across sessions. **C.** Same as **B.** but for total distances along C target axis.

To quantify the amount of separation and the consistency of the ordering along the target axes, we first centered projected neural states on a reference target, B1 and C1, respectively (see Supplementary Fig. S6 for examples). Within this reference frame, we then summed the ordered pairwise differences between neural states corresponding to adjacent target positions, while preserving the sign implied by the physical target order. We quantified state space separation and ordering separately for the B targets (B1-B2, B2-B3, etc.) along the B target dimension for each session and trial epoch (Fig. 5B), and correspondingly for C targets along the C target dimension (Fig. 5C). This yielded a measure of spatial consistency, where positive values reflect alignment between neural and physical target ordering.

For both monkeys, we found positive total separation values, indicating that neural representations along the B axis were organized according to physical space (Fig. 5B). Using repeated-measures ANOVA, we found that separation of neural states was significantly different between the trial epochs in PMd and PRR of monkey K (repeated-measures ANOVA, PMd: F_(4,36)_ = 42.7, p = 3.38e-13; PRR: F_(4,36)_ = 73.7, p = 7.74e-17) and monkey L (PMd: F_(4,64)_ = 7.45, p = 5.45e-05; PRR: F_(4,64)_ = 6.77, p = 1.31e-04). For monkey K, we found that separation along B target axis decreased significantly towards the end of the first reach in PMd suggesting collapsing information about the first reach towards its end along this dimension (see Supplementary Table S3 for pairwise comparisons). In contrast, in PRR this decrease occurred later and was less pronounced, suggesting that even at the end of the first reach, PRR preserves information about the position of the first target (corresponding to the monkey’s current arm position). In monkey L, there was no obvious difference between PMd and PRR.

Total distance along the C target axis (Fig. 5C) differed between trial epochs in PMd and PRR of monkey K (PMd: F_(4,36)_ = 7.68, p = 0.0001; PRR: F_(4,36)_ = 175.7, p = 9.06e-13) and monkey L (PMd: F_(4,64)_ = 22.3, p = 1.40e-11; PRR: F_(4,64)_ = 18.0, p = 6.27e-10). In line with the decoding results, highest separation of neural states was reached around the start of first reach in PMd and slightly later in PRR, suggesting encoded information about the second reach target before the first reach was completed (see Supplementary Table S4 for pairwise comparisons). In contrast, in monkey L, neural states for the second reach targets only started separating around end of the first reach, which is consistent with the notion that monkey L did not plan the second reach ahead of time.

Together, these results indicate that in the certain condition information about the first and second reach target of an action sequence is encoded along independent dimensions in both PMd and PRR of both monkeys. The earlier separation of C target related neural states in monkey K supports the idea that this animal was planning the full action sequence in advance, unlike monkey L.

### Proactive planning of potential second reach targets

In addition to comparing action sequence planning between premotor and parietal cortices, our main research question was whether the two potential targets presented during proactive planning in uncertain trials were reflected in PMd and PRR. The decoding analysis in Fig. 3 provides a first hint supporting this hypothesis. If the monkey proactively prepared for the two out of four remaining potential motor goals, a 4-way decoder would not perform perfectly, but still achieve above-chance performance (Fig. 3B). The above-chance but only intermediate level decoding performance observed in PMd prior to the completion of the first reach during uncertain trials in monkey K (Fig. 3C) suggests that the monkey engaged in some level of planning even before the second target was revealed.

We can test this idea more directly by making use of the independent neural dimensions for B and C targets. Proactively preparing for two potential second reach targets makes a testable prediction about how neural states would shift along the C target axis compared to planning an unambiguous single target. If two potential targets are simultaneously considered, then neural states during uncertain trials should deviate systematically from those in certain trials. Specifically, this deviation should scale with the distance between target and distractor, i.e., the greater the spatial separation between the two potential targets, the greater the expected shift in neural state. Note that this prediction is independent of the question whether considering both potential targets is achieved by co-representing both target positions (Cisek and Kalaska, 2005; Klaes et al., 2011; Suriya-Arunroj and Gail, 2019; Thura et al., 2022) or by strategically aiming at a midway position (Wong and Haith, 2017; Alhussein and Smith, 2021; Meirhaeghe et al., 2023; see Discussion section also). To test the prediction of proportional shift, we projected neural data from uncertain trials onto the C target axis previously identified in the certain condition. As the second target is not uniquely specified during the first reach in the uncertain condition, the C target axis was defined using data from the certain condition. When time-resolved neural activity from the uncertain condition was projected onto this C target axis, neural states separated according to the subsequent target C position after the end of the first reach, indicating that this axis indeed also captures C target information in the uncertain condition (see Supplementary Fig. S4). Next, for each target, we computed the distance between neural states associated with the same C target between certain and uncertain trials (ΔC_proj_) and then grouped them by the physical distance between target and distractor (Fig. 6A). Since in the ideal case neural distance should increase linearly with increasing target-distractor distance (Fig. 6B), we fitted linear regression models to ΔC_proj_ (Fig. 6C).

**Figure 6:**
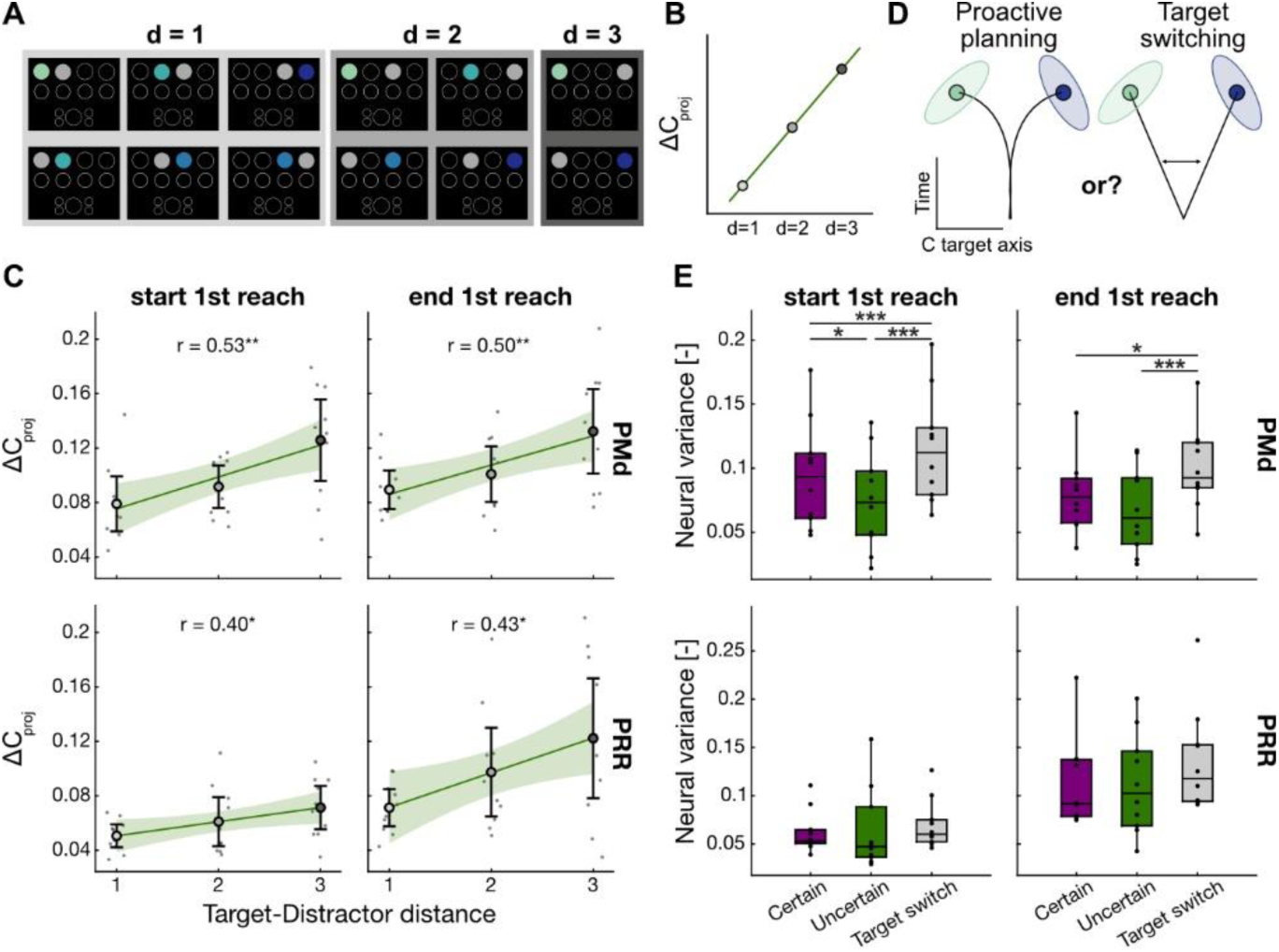
Proactive planning of potential second reach targets of monkey K. **A**. Grouping of trials depending on the distance between C target and distractor. **B**. Hypothetical distance between neural states of certain and uncertain trials along C target axis (ΔC_proj_). If the potential C targets are planned proactively, neural states should shift systematically with target-distractor distance. **C**. Distance between certain and uncertain neural states (ΔC_proj_) for different target-distractor distances for PMd (top row) and PRR (bottom row) at the start (left) and end (right) of the first reach. Large dots indicate session average and small dots individual sessions (N = 10). Color of large dots indicates target-distractor distance. Error bars depict 95% confidence intervals across sessions. Green lines show linear regression fit with shaded areas indicating 95% confidence intervals of that fit. *p<0.05, **p<0.01, and ***p<0.001 for linear regression. **D**. Schematic depiction of proactive planning and target switching hypothesis. Monkey might prepare for both potential second reach targets simultaneously until true target location is disclosed (left) or switch between two targets from trial to trial (right). **E.** Variance of neural states in uncertain trials with extreme target-distractor distance (green) compared to certain trials (purple) and simulated data in which each trial reflects exclusive planning for one or the other target (gray). Box plots indicate median and first and third quartiles across sessions (N = 10). Black dots and lines indicate session pairs. *p<0.05, **p<0.01, and ***p<0.001 for two-sided post hoc tests after significant repeated-measures ANOVA.

We found a significant positive linear relationship at the start and end of the first reach in PMd (start first reach: r = 0.53, p = 0.003; end first reach: r = 0.50, p = 0.006) and PRR (start first reach: r = 0.40, p = 0.03; end first reach: r = 0.43, p = 0.02) of monkey K, supporting the idea that neural states are shifted systematically with increasing target-distractor distance (Fig. 6C).

However, this observed shift could in principle also arise from trial-to-trial switching, i.e., the monkey could have planned for one potential target on some trials and the other on the rest, rather than simultaneously considering both options. To distinguish these possibilities (Fig. 6D), we focused on the extreme case of target-distractor distance (d = 3) and compared the observed trial-to-trial neural variance to simulated data in which each trial reflects exclusive planning for one or the other target. If monkey K considered the two positions simultaneously within each trial (hypothesis “both”), we would expect lower neural variance compared to when repeatedly switching between targets (hypothesis “switch”).

To test which of the two hypotheses better fits our empirically observed data in the uncertain trials, we compared against two reference distributions of variances. On the one hand, we used the neural variances observed in certain trials. This is because the hypothesis “both” implies the same (aside from noise) neural trajectory in every repetition of a specific target-distractor constellation. Hence, the variance in these trajectories should match approximately the variances observed for single certain targets. On the other hand, for the hypothesis “switch”, we estimated the expected variance by simulated target switching (see Methods).

In PMd, repeated-measures ANOVA revealed significantly different neural variances between the different models at the start and end of the first reach (repeated-measures ANOVA, start first reach: F_(2,18)_ = 28.9, p = 2.42e-06; end first reach: F_(2,18)_ = 10.7, p = 8.62e-04). Post-hoc tests showed that indeed neural variance in uncertain trials during both periods was significantly lower than for the “switch” model and not higher than in the certain trials (Fig. 6E; see Supplementary Table S5 for pairwise comparisons). This pattern of variances suggests proactive consideration of both potential reach targets instead of repeated switching between both options.

In contrast, results from PRR are less conclusive since they do not show a significant difference in trial-to-trial variance between the three groups around the start of the first reach (F_(2,18)_ = 1.13, p = 0.35). At the end of the first reach, we found a trend for lower variance for certain and uncertain trials compared to the switching model, which turned out to be not significant (F_(2,18)_ = 3.16, p = 0.07). This suggests that while PRR reflects the distance between target and distractor similar to PMd (Fig. 6C), it may not encode both options on a single-trial basis, as observed in PMd (Fig. 6E, top).

For completeness, we performed the same analyses for monkey L (Supplementary Fig. S7). As expected based on the decoding analyses, and consistent with the notion that monkey L might have performed the task in a successive manner rather than planning ahead, we did not find a systematic shift of neural states depending on distractor position or differences in neural variance between conditions. These results suggest that monkey L neither planned ahead certain subsequent targets nor did monkey L proactively plan for potential second reach targets.

## Discussion

We studied whether areas of the frontoparietal cortex reflect sequence planning when executing two predetermined consecutive reaches, and proactive planning when preparing a subsequent selection between two potential targets. Animals performed two types of action sequences in which the locations of the first and second reach targets were either instructed together at the beginning (certain trials) or sequentially, with the second target location only being revealed after the end of the first reach (uncertain trials). In both animals, reaction and movement times were shorter in certain than in uncertain trials, particularly for the second reach, indicating that both animals benefited from advance knowledge of the second target. Neural population analyses showed that in both animals, the dorsal premotor cortex (PMd) and the parietal reach region (PRR) encode the first and second reach targets along independent neural dimensions. The time at which the second target became encoded, however, differed between the animals and pointed to two different planning strategies. In monkey K, a known second target was encoded in PMd and PRR before the end of the first reach, and in uncertain trials neural activity reflected both potential second targets, indicating proactive planning. In monkey L, the second target was encoded only around or after the end of the first reach in both conditions, consistent with a consecutive planning strategy in which the second reach is planned only once the first is completed. We will first discuss how our results on action sequence planning, particularly in the parietal cortex, compare to previous findings. We then discuss the proactive representation of potential subsequent reach targets observed in monkey K, and finally the differences between the two animals.

In the certain condition, we studied the planning of sequences of single-target actions. From previous work, it is only partially clear how the posterior parietal cortex supports such planning. Batista and Andersen (2001) reported that PRR neurons mainly represent the next, immediately pending reach. In their task, the monkeys were trained to perform single reaches, and only in some trials did a second cue, visible throughout the trial, instruct the animals to perform an intervening reach. This required the animals to postpone the initial single-reach plan and update it with the new intervening reach before executing the initially planned reach. In contrast, Baldauf et al. (2008) reported that most PRR neurons encode both reach goals of a double-reach sequence. They used a block design in which the animals knew whether they had to perform a single or a double reach, both component reaches were cued at the beginning of the trial, and the spatial relationship between the first and the second target remained fixed throughout the experiment. Coding of known subsequent reaches in PRR might therefore depend on a consistent pairing of the two component movements, which would allow the sequence to be treated as a single, fused two-component movement. Our design helps to resolve this question: each first target (B level) could be followed by any of the four second targets (C level), and both targets had to be selected against a distractor according to a memorized color sequence. Because the first and second targets varied independently, we could separate the information carried about each of them.

In both animals, PRR encoded the first and second targets along independent dimensions of population activity. In monkey K, PRR encoded the second target before the first reach was completed. At the same time, it preserved information about the first target - the current reach endpoint - until the end of the first reach. In monkey L, by contrast, PRR encoded the second target only around or after the end of the first reach, although both animals were exposed to the same visual stimuli throughout the memory period. Encoding of a subsequent reach goal in PRR is thus not an obligatory consequence of the goal being known or visible, but depends on whether the animal plans the sequence ahead. This complements Baldauf et al.’s (2008) observation of single neurons carrying both goals during the memory period before the onset of the planned action sequence in parietal cortex.

As for PMd, previous reports indicate that it represents planned successive component actions before the sequence is initiated (Shanechi et al., 2012; Nakajima et al., 2022; Wang et al., 2024). In monkey K, we likewise found that planning of a known second reach began in PMd before the onset of the first reach, and earlier than in PRR. In both animals, PMd, like PRR, encoded the two component reaches along independent neural dimensions. This seems to differ from the multiplicative interaction of directional tuning that (Wang et al., 2024) observed prior to movement onset.

Focusing on motor preparation rather than on reach goal representations, Zimnik and Churchland (2021) argued that consecutive component actions are generated separately, with the second action being prepared only during the execution of the first, and they found execution of the first movement and preparation of the second in separate neural dimensions during this phase. Our independent coding of the two component reaches is consistent with this separation. In monkey K, however, the independent dimensions were present not only during the ongoing first reach but already during the preparatory period before its onset. Since our analyses concern reach goal representations rather than motor preparation in the narrow sense (Supplementary Fig. S3), both observations may be compatible: the goal of a second reach can be represented early, while its detailed motor preparation might still follow during the first reach.

Neural encoding of subsequent actions in our study is not explained by gaze-related neural responses. Neurons in PRR (Batista et al., 1999) and in PMd (Boussaoud et al., 1998; Pesaran et al., 2006) have been shown to encode reach goals with a strong impact of gaze direction. To study reach representation physically in unconstrained animals, we opted for a task design that allowed the animals to freely look around. Changes in gaze depending on the second reach target did not explain the neural selectivity for reaching targets in PMd. Instead, shifts in gaze might be the consequence (rather than the cause) of preceding covert planning of subsequent movements in a sequence.

In the uncertain condition, we studied the planning of sequences of reach movements when the subsequent target is not revealed until the first reach is completed. Whether premotor and parietal cortices reflect proactive consideration of pending action goals while engaging in another has not yet been studied. Previous work distinguishing proactive from reactive behavior defined proactive cognitive control as maintaining goal-relevant information in preparation for an expected future demand (Mäki-Marttunen et al., 2019; Kwashie et al., 2023). In our uncertain trials, the animals anticipated an instruction that would resolve a pending choice only after the preceding reach was completed (future demand). This condition did not allow planning a definite second reach ahead of time, but it narrowed the options down from four to two (goal-relevant information). In monkey K, these two options were reflected in PMd and PRR at the start and at the end of the first reach: neural states along the C target axis shifted systematically, and this shift scaled with the distance between the potential target and the distractor. No such shift was found in monkey L, consistent with its consecutive planning in the certain condition. The findings in monkey K suggest that an uncertain subsequent choice can be proactively considered during the planning and execution of a preceding action, even though it is not relevant for selecting the first target or for performing the movement towards it. That this information is reflected in parietal and premotor areas suggests that such proactivity is not restricted to abstract representations (here: the instructed color sequence), but includes brain areas known for spatially selective reach goal representations.

PMd and PRR have previously been shown to reflect two spatial reach options in single-step decision tasks, encoding two immediately pending options until the correct one is known (Cisek and Kalaska, 2005; Klaes et al., 2011). Single-trial analyses show that memory-guided tasks with a late, balanced instruction of the reach target, which mostly do not let the monkeys choose freely, discourage premature selection of one of the targets (Cisek and Kalaska, 2005; Klaes et al., 2011; Suriya-Arunroj and Gail, 2019). This suggests genuine neural co-encoding of both options rather than an average across trials with alternating bias towards one or the other option, as seen in other task designs (Dekleva et al., 2018). In our data, trial-to-trial neural variability in PMd of monkey K likewise argued against repeated switches between the two potential targets and in favor of stable consideration of both. In PRR, neural states shifted with the target-distractor distance as in PMd, but the variance analysis did not distinguish between the two alternatives, so PRR may reflect the spatial configuration of the two options without encoding both on a single-trial basis. Our state-space analyses also cannot distinguish truly simultaneous encoding of both targets from a single “midway” plan towards an averaged position between them (Wong and Haith, 2017; Alhussein and Smith, 2021; Meirhaeghe et al., 2023): unlike a population tuning profile, a neural state at a given time is a single point in state space and therefore cannot be bimodal. For the current research question, this distinction is secondary, since both cases indicate proactive consideration of the two potential subsequent actions.

The neural differences between the two animals are consistent with their behavior. Both animals benefited from knowing the second target in advance, but monkey K showed a larger reduction of second-reach reaction times (about 40%, compared to about 20% in monkey L). Monkey L also performed the second reach very slowly in both conditions, suggesting that it postponed substantial processing to the time after the first reach even when the full sequence was known. In addition, monkey L had a lower hit rate and, despite several months of training, reached high performance only with a prolonged (additional 250 ms) presentation of the color cues. Together, this suggests that planning subsequent actions ahead was difficult for this animal and that it relied on a consecutive strategy, memorizing the color sequence and translating it into a reach goal only when the next reach was due. Such a strategy would account for both the late encoding of known second targets (certain condition) and the absence of proactive planning (uncertain condition) in monkey L. With two animals, we cannot determine the origin of this difference. One possible factor is the marked age difference between monkey L (20 years old) and monkey K (7 years old) at the time of the experiment. In humans, a motor-associated form of proactive behavior, anticipatory movement planning that ensures a comfortable posture at the end of a goal-directed movement, develops late in childhood (Thibaut and Toussaint, 2010; Weigelt and Schack, 2010; Stöckel et al., 2012) and declines with age (Wunsch et al., 2017).

In conclusion, in both animals, PMd and PRR encoded the first and second goals of a reach sequence along independent neural dimensions, in a task in which the two goals varied independently and had to be selected according to a memorized color sequence. When the second goal became represented depended on the animal’s planning strategy. With a consecutive strategy (monkey L), the second goal was represented only once the first reach was completed, when it had become the immediately pending reach. With advance planning (monkey K), a known second goal was represented in PMd and PRR before the first reach was completed, and when the second goal was still uncertain, both potential options were proactively considered. Such proactive planning allows subjects to prepare as well as possible for pending decisions based on the information available so far, by considering potential subsequent action goals while executing the current action.

## Materials & Methods

### Animals

Two rhesus macaques (Macaca mulatta) are used in the presented study: monkey K (age: 7 years, weight: 12.8 kg) and monkey L (age: 20 years, weight: 7.7 kg). Both animals have participated in a previous electrophysiological study using wireless recording techniques (Berger et al., 2020). Both animals were previously implanted with two 32-channel chronic floating micro-electrode arrays (FMA, Microprobes for Life Sciences) in the dorsal premotor cortex (PMd) and parietal reach region (PRR) of the right hemisphere each. PMd arrays were located posterior to the knee of the arcuate sulcus. In both monkeys, the more anterior array was directly adjacent to the knee of the arcuate sulcus, the more posterior array was still in the anterior half of the distance between arcuate and central sulcus (Fig. 3A). Surgical implantation and custom implant design have been described elsewhere (Berger et al., 2020; Ahmed et al., 2022). In brief, coordinates for craniotomies were based on pre-surgical MRI scans and the array connectors (Omnetics Connector Corporation, Minneapolis, USA) were placed in a custom-fitted array chamber contralateral to the craniotomy.

The animals were group-housed in the animal facility of the German Primate Center in Göttingen in social groups with at least one male conspecific. Cage sizes exceeded German and European regulations and provided access to natural light and outdoor space. The animals were provided with an enriched environment consisting of several wooden structures and toys. All procedures complied with the European Directive 2010/63/EU regulating the use of animals in research, German Law, and have been approved by the responsible regional authorities (Niedersächsisches Landesamt für Verbraucherschutz und Lebensmittelsicherheit (LAVES)) under the permit numbers 3392-42502-04-13/1100 and 33.19-42502-04-18/2823.

### Apparatus

The setup for training and recording the animals has previously been described (Calapai et al., 2017; Berger et al., 2018; Hansmeyer et al., 2023). In short, we used a custom-built testing and training device called ‘XBI’ (eXperimental Behavioral Instrument) which was attached to one side of the testing area adjacent to the group housing of the animal. The XBI in this study used a laptop computer (MacBook Air 1.6 GHz Intel Core i5, 8 GB RAM, macOS High Sierra version 10.13.6 (monkey K), MacBook Air 1.6 GHz Intel Core i5, 4 GB RAM, macOS Catalina version 10.15.7 (monkey L)) and a custom-built microcontroller (based on Teensy 3.5) for stimuli presentation and register the touches of the animal on a touchscreen (ELO 1537L (monkey K), ELO 1590L (monkey L)). The task was controlled by the open-source software MWorks (version 0.8 (monkey K), version 0.10 (monkey L); https://mworks.github.io/). For offline gaze analysis, we installed a camera above the screen on the XBI. Using a Raspberry Pi zero (Raspberry Pi Ltd.) with the Raspberry Pi camera module v2 (Raspberry Pi Ltd.) we collected one video of the face of the animal per trial (see example frame in Supplementary Fig. S2A). A trigger signal was sent from the XBI at the beginning of each trial to start the recording and at the end of each trial to stop the recording. Videos were collected with a resolution of 1920×1080 at 25 fps. For better visibility of the pupil, we have additionally placed an LED strip around the screen during the later recordings with monkey L.

### Behavioral task

We trained two monkeys to perform a memory-guided double-step action selection task (Fig. 1). In each trial, the animals had to perform two reaches on a touchscreen. Each trial started with the appearance of the start button (white circle (diameter: 4.8 cm) in the bottom). Upon touching the start button four further circles of the same size (diameter: 4.8 cm) appeared in the middle and top row of the touchscreen. Each row contained one target and one distractor. For each reach in each trial one target and one distractor location was randomly chosen from four possible horizontally aligned locations (first reach B1-B4; second reach C1-C4). Small colored circles (diameter: 2.4 cm) left and right of the start button indicated the correct target color for each reach. The lower color indicated the correct target color for the first reach (middle row). The upper color indicated the correct target color for the second reach (top row). 1600 ms to 2400 ms after touching the start button the color cues as well as the start button disappeared which serves as the go cue for the animals. Both reaches had to be completed within 4 seconds. The first target and distractor disappeared when the first target was touched.

During certain trials, all targets and distractors appeared in their corresponding color from the time of color cue onset. This allowed the animals to plan both reaches ahead of time. During uncertain trials, the animals were informed about the correct reach target in a sequential manner. When touching the start button, the target and distractor for the second reach were shown in gray. At this point, the animals knew the correct target color for both reaches (indicated by the small circles next to the start button) and the location of the first reach target. When touching the first target, the upper two circles changed color revealing the correct second reach target. Certain and uncertain trials were randomly interleaved.

For monkey L certain and uncertain trials were equally likely. For monkey K 52.5% of trials were certain, 25% were uncertain. For the remaining trials, monkey K was presented with a third condition, which is not analyzed here. For this condition the location of the target and the distractor for the second action could swap at different times during the trial, meaning that the two shown circles for the second reach exchanged their color. Despite intensive training, monkey L showed lower performance and slower movements (Fig. 2) for the second reach, while performing similar to monkey K for the first reach. We decided to record data from him with a modified version of the task where the color cues for the second reach remained visible for additional 250 ms after the go cue (disappearance of the start button). Given reaction and movement times, the cue still disappeared clearly before finishing the first and initiating the second reach, such that memory-guided performance of the second reach was necessary. Yet, these behavioral differences might indicate that monkey L was less strongly planning the second movement ahead of time.

We collected 10 sessions from monkey K and 17 sessions from monkey L. Monkey K learned the task well and had a performance of 91.0 ± 6.1% (mean ± std) and performed 683 ± 113 successful trials per session. Monkey K performed additional 195 ± 37 trials per session with the third condition described above whose data is not analyzed here. Monkey L had an overall task performance of 57.6 ± 2.6% and performed 354 ± 72 successful trials per session. Monkey K performed the first reach with a hit rate of 94.9 ± 6.0% and the second reach with 97.0 ± 2.0%. In comparison, monkey L achieved a hit rate of 90.1 ± 3.7% for the first reach and 66.0 ± 2.7% for the second.

### Neural recordings and preprocessing

We recorded neural activity using two wireless head stages (96-channel Exilis Headstage, Blackrock Microsystems LLC) on the chronic implant. The neural signal was digitized with 16-bit amplitude resolution on the head stages and wirelessly transmitted at 12-bit resolution to the four receiving antennas above the testing area at 3.05 GHz, respectively 3.375 GHz carrier frequency. The signal was then processed with a 256-channel data acquisition system (Cereplex Direct, Blackrock Microsystems LLC). We recorded raw and high-pass filtered signals (250 Hz Butterworth filter 4^th^ order). After the experiments, we manually sorted stored spike waveforms using Blackrock Offline Sorter (Blackrock Microsystems LLC, Salt Lake City, USA). One session from monkey K was preprocessed as described in (Hansmeyer et al., 2023). We excluded a unit if its trial-averaged firing rate was lower than 1 Hz for any B target location. Spike trains of each unit and trial were convolved with a normalized Gaussian kernel (SD = 50 ms) and sampled at 200 Hz to obtain spike densities.

We analyzed data using MATLAB 2018b and 2023a (The MathWorks Inc.). For visualizations, we used the MATLAB toolbox gramm (Morel, 2018) and Affinity Designer for figure assembly (Serif (Europe) Ltd, Nottingham, UK).

### Offline gaze analysis

For offline gaze analysis, individual frames from the video recordings of the monkeys’ faces were manually labelled using DeepLabCut (Mathis et al., 2018) and used to train a model (based on ResNet-50) for pupil detection. Throughout this project, a third animal had been trained on the same task and recorded at the same setup. Due to array failure, we could not include this animal in this study. We have trained one DLC model with labelled frames from monkey K and the third animal. This model achieved a train error of 2.88 pixels and a test error of 6.98 pixels, and was used to analyze videos recorded from monkey K. After collecting data from monkey L, we have retrained that model with additionally labelled frames from monkey L. The updated model achieved a train error of 3.1 pixel and a test error of 7.67 pixels. The updated model was used to analyze videos recorded from monkey L. Labels of the pupil position as well as eye lid position were used to analyze gaze behavior.

### Behavioral analyses

Reaction times were defined as the time it took for the monkeys to release the fixation point after the go cue (first reach) or to release the first target after reaching it (second reach). Movement times were defined as the time taken from releasing the fixation point to touching the first target, or from releasing the first target to touching the second target.

### Decoding of second reach target

We used support vector machines (SVMs) to decode the location of the second reach target based on neural population activity. A separate decoder was trained for each monkey, session, brain area, and trial condition. We analyzed decoding performance during the time interval aligned to end of first reach (-500 to +500 ms) with sliding windows (200 ms duration, 50 ms shift). We used the number of spikes in each window as input to the decoder. To ensure balanced datasets, we matched the number of trials between the certain and uncertain conditions and applied 20-fold cross-validation. To assess statistical significance, we performed 1000 permutations with randomly shuffled class labels for the same time interval. For each trial type, area, session, and monkey, we generated a null distribution of decoding performances and defined the significance threshold as the 95th percentile of this distribution. For monkey K, this threshold ranged from 30.1% to 30.6% and for monkey L from 30.1% to 30.7%. To apply a conservative criterion, we rounded up the upper end of this range for each monkey, which resulted in a significance threshold of 32% for monkey K and 31% for monkey L.

We obtained the significance thresholds for the gaze decoding analogous to the neural counterpart. This threshold ranged between 26.5% to 27.8% for monkey K; and 27.4% to 30.4% for monkey L. The final significance thresholds were then computed as 28% and 31%, for monkey K and monkey L, respectively.

In order to extract the latency after which the second reach target can be decoded based on neural data from PMd and PRR or based on the pupil position, we used SVM decoders with data aligned to the end of the first reach. For each session, respectively fold for the eye data, we mark the first time of two consecutive time points with a higher decoding performance than chance as the latency. We report mean and confidence interval across sessions for the brain areas and across folds for the eye data.

### Neural state space analysis using dPCA

We used demixed principal component analysis (dPCA) to find dimensions that best capture variance in neural activity related to the first and second reach target (Kobak et al., 2016). We first soft-normalized (Elsayed et al., 2016) spike densities of all recorded units by dividing each unit’s activity by its range across all time points and trials plus a constant (2 Hz) to avoid division by zero. This was done for five independent time intervals: aligned to go cue (-200 to 100 ms), start of first reach (-200 to 100 ms), end of first reach (-100 to 200 ms), start of second reach (-200 to 100 ms) and end of second reach (-300 to 0 ms). Next, we centered each unit by subtracting the mean activity across all trials for each time point to remove any time-related fluctuations shared across conditions. Finally, we trial-averaged spike densities for each condition and concatenated them, resulting in an (number of units x timepoints x target B locations x target C locations) input matrix. We set the dimension of the dPCA output space to m = 10 and included B target, C target, and their interaction as task parameters. While no strict out-of-sample or additional regularization was applied, results turned out to be robust against parameter variations.

We computed dPCA for each time interval, area, and session independently. We then time-averaged the normalized spike densities within a time interval of 150 ms aligned to the corresponding event (-100 to 50 ms around go cue, start of first reach, end of first reach, and start of second reach) or 150 ms before the event (-150 to 0 ms around end of second reach). These time-averaged spike densities were then projected onto the first dPC capturing most B target related variance (B target axis) and onto the first dPC capturing most C target related variance (C target axis). To quantify the separation of neural states along B target axis, we computed the total distance between neural states corresponding to B1 through B4 along the B target dimension for each session and trial epoch. Specifically, we first computed the average neural projection onto the B axis for each of the four possible B targets and centered these projections on the B1 state. Within this B1-centered reference frame, we then calculated pairwise differences between neural states of spatially adjacent targets based on their physical layout. To capture the degree and direction of spatial organization, we summed these differences while preserving their signs. Positive values indicate that the neural representation follows the physical ordering of target positions, whereas negative values reflect a mismatch between neural and spatial ordering. We repeated the same analyses for neural states projected on C target axis.

### Cross-projections onto B and C target axes

To determine if information about the B and C target is encoded along independent dimensions, we quantified the amount of target-related variance explained by each axis. We first averaged soft-normalized spike densities grouped by B targets. Then we projected these trial averages onto both the B and C target axes and computed the variance along each axis. Next, we normalized the captured variance by the sum of the variance of the individual units across B targets and averaged across time intervals and sessions. To determine how much variance could be captured by chance, we adapted the previously used cross-projection alignment test (Elsayed et al., 2016). In brief, we first computed the covariance matrix from trial-averaged normalized spike densities and sampled random axes biased by the covariance. We then projected neural data onto these randomly sampled axes and calculated the corresponding variance. We repeated this step 5000 times for each session. Finally, we determined the lowest lower and highest higher limit of the 95% confidence interval for each brain area across sessions, monkeys, and time intervals. The same procedure was applied to compute the variance explained for C target-related activity.

To test if neural states in the certain condition are shifted along the C dimension in the uncertain condition, we projected neural activity of uncertain trials onto the C target axis previously extracted from certain trials. We then computed the neural states by averaging projections for each C target and trial type independently. We then computed the Euclidean distance between certain and uncertain states (ΔC_proj_) and averaged them for each possible target-distractor distance. We computed ΔC_proj_ for each session, area, and trial epoch independently. We then fitted linear regression models to ΔC_proj_. We report the correlation coefficient r and p-value in the main text.

Shifts in neural states between certain and uncertain trials could arise either from true proactive planning of multiple potential targets or from trial-to-trial switching between planning one target or the other. To distinguish between these two possibilities, we quantified neural variance in uncertain trials with the largest target-distractor distance for each time epoch, area, and session. The rationale was that proactive planning of both targets should lead to lower trial-to-trial variability compared to a switching strategy. To simulate the target-switching scenario, we assumed that each potential target was planned with equal probability and that the monkey maintained its choice throughout the trial. For each session, we estimated the mean and standard deviation of neural states for targets C1 and C4 based on certain trials. Using these parameters, we generated normal distributions and randomly sampled half the number of uncertain trials from each distribution to create synthetic switching data. We computed the resulting variance and repeated this procedure 5000 times, generating a distribution of expected variance for each session, area, and time interval. We then compared the observed neural variance to the average variance of these distributions.

## Acknowledgements

We thank Ralf Brockhausen, Sina Plümer, Klaus Heisig, Leonore Burchardt, Daniela Lazzarini, Ronja Mielsch, and Luisa Klotz for technical support and/or help with the animals. We thank Attila Trunk, Naubahar Agha, and Michael Berger for helpful discussions on the early ideas of the study.

## Author contributions

Conceptualization: LH, AG; Data collection: LH; Data analysis: LKA, LH, EI, MF; Data visualization: LKA, LH, EI, MF; Drafting of manuscript: LH, LKA, EI, MF, AG; Editing and revision of manuscript: LH, LKA, EI, MF, AG; Funding acquisition: AG.

## Data availability

Data for reproducing figures and statistics is publicly available in the GRO.data repository at https://doi.org/10.25625/UQLESL. Further information and requests for resources should be directed to Alexander Gail.

## Code availability

Code for reproducing figures and statistics is publicly available in the GRO.data repository at https://doi.org/10.25625/UQLESL.

## Overview of supplementary information

### Figures

Supplementary Figure S1: Example responses of single units to different second targets

Supplementary Figure S2: Offline eye tracking

Supplementary Figure S3: Decoding reach endpoints versus directions

Supplementary Figure S4: Projections of neural states on C target axis

Supplementary Figure S5: Projections of neural states on B target axis

Supplementary Figure S6: Neural states along B and C target axes in the certain condition

Supplementary Figure S7: Proactive planning of potential second reach targets of monkey L

### Tables

Supplementary Table S1: Summary of recording sessions

Supplementary Table S2: Post-hoc results for decoding latencies (Fig. 3E-F)

Supplementary Table S3: Post-hoc results for total distance along B target axis (Fig. 5B)

Supplementary Table S4: Post-hoc results for total distance along C target axis (Fig. 5C)

Supplementary Table S5: Post-hoc results for neural variance (Fig. 6E)

