## Supplementary Material for "Proactive neural motor-goal representations in a sequential action selection task"

**Corresponding author**:

Alexander Gail (agail@dpz.eu )



Proactivity, decision making, sequence planning, sensorimotor cortex, freely moving

### Overview of supplementary information

#### Figures



| | |
|---|---|
| Supplementary Figure S1: Example responses of single units to different second targets | 3 |
| Supplementary Figure S2: Offline eye tracking | 4 |
| Supplementary Figure S3: Decoding reach endpoints versus directions | 5 |
| Supplementary Figure S4: Projections of neural states on C target axis | 7 |
| Supplementary Figure S5: Projections of neural states on B target axis | 8 |
| Supplementary Figure S6: Neural states along B and C target axes in the certain condition | 9 |
| Supplementary Figure S7: Proactive planning of potential second reach targets of monkey L | 10 |



#### Tables



| | |
|---|---|
| Supplementary Table S1: Summary of recording sessions | 11 |
| Supplementary Table S2: Post-hoc results for decoding latencies (Fig. 3E-F) | 12 |
| Supplementary Table S3: Post-hoc results for total distance along B target axis (Fig. 5B) | 13 |
| Supplementary Table S4: Post-hoc results for total distance along C target axis (Fig. 5C) | 14 |
| Supplementary Table S5: Post-hoc results for neural variance (Fig. 6E) | 15 |

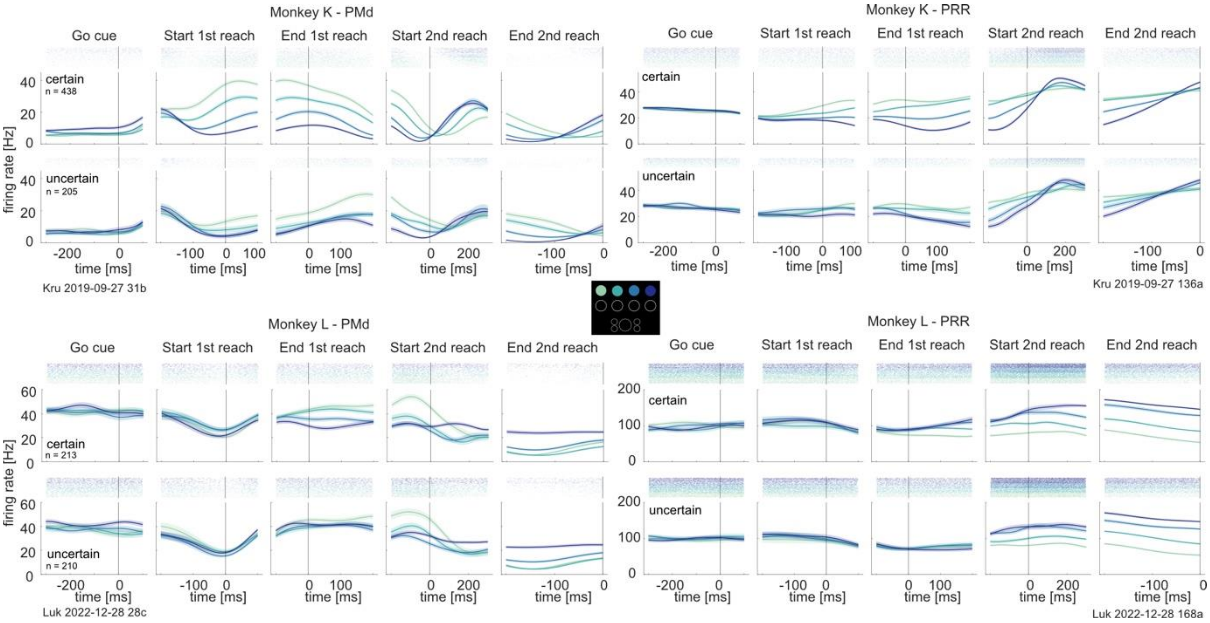


**Figure S1: Example responses of single units to different second targets.** Cells from the areas PMd and PRR and both animals tuned to the target location of the second reach. For each cell the data is aligned to five different trial events (go cue, start first reach, end first reach, start second reach, end second reach). The upper row within each subfigure shows the activity during the certain condition trials (K: n=438 trials; L n=213 trials), the lower row shows the activity during the uncertain condition trials (K n=205 trials; L n=210 trials). The colors correspond to the four possible target locations of the second reach. Shaded areas show standard error. The upper two cells in the upper row are from monkey K, the lower two from monkey L. Cells in the left panel were recorded in PMd; cells in the right panel were recorded in PRR.

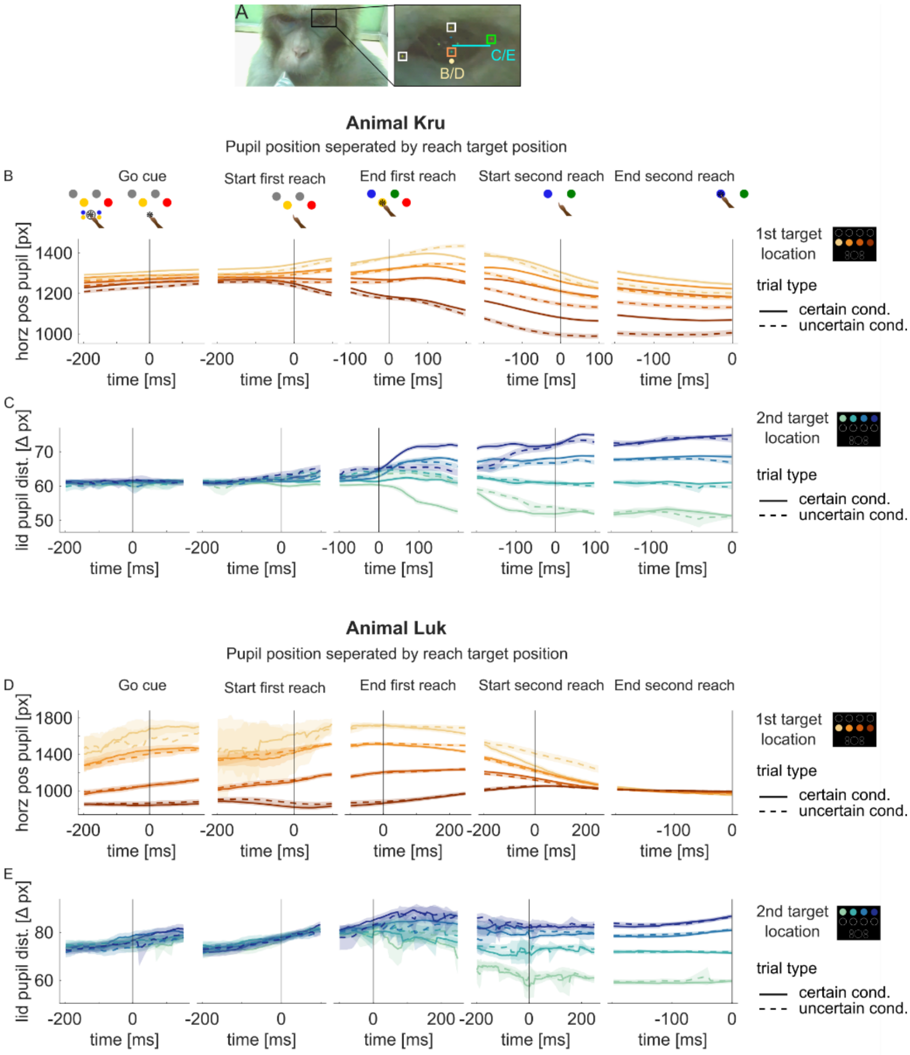



**Figure S2: Offline eye tracking.** While the animals performed the task, we recorded videos showing the face of the animal (A left side). For offline gaze analysis, we used DeepLabCut (Mathis et al., 2018) to track four marker positions around the left eye of the animal (panel A right side). **B**. horizontal position of the pupil (marker highlighted in orange box in panel A) aligned to the go cue and start and end of both reaches from monkey K. The colors correspond to the four possible target location of the first reach. Solid lines show data from certain trials, dashed lines from uncertain trials. **C**. Horizontal difference between the pupil (marker highlighted in orange in **A**) and the left side of the eye lid (marker highlighted in green in **A**) aligned to the start and end of both reaches. Colors correspond to the four possible target locations of the second reach. Solid lines show data from certain trials, dashed lines from uncertain trials. The average data across all sessions is shown. Shaded areas correspond to 95% confidence interval. **D** and **E** show the same for monkey L.

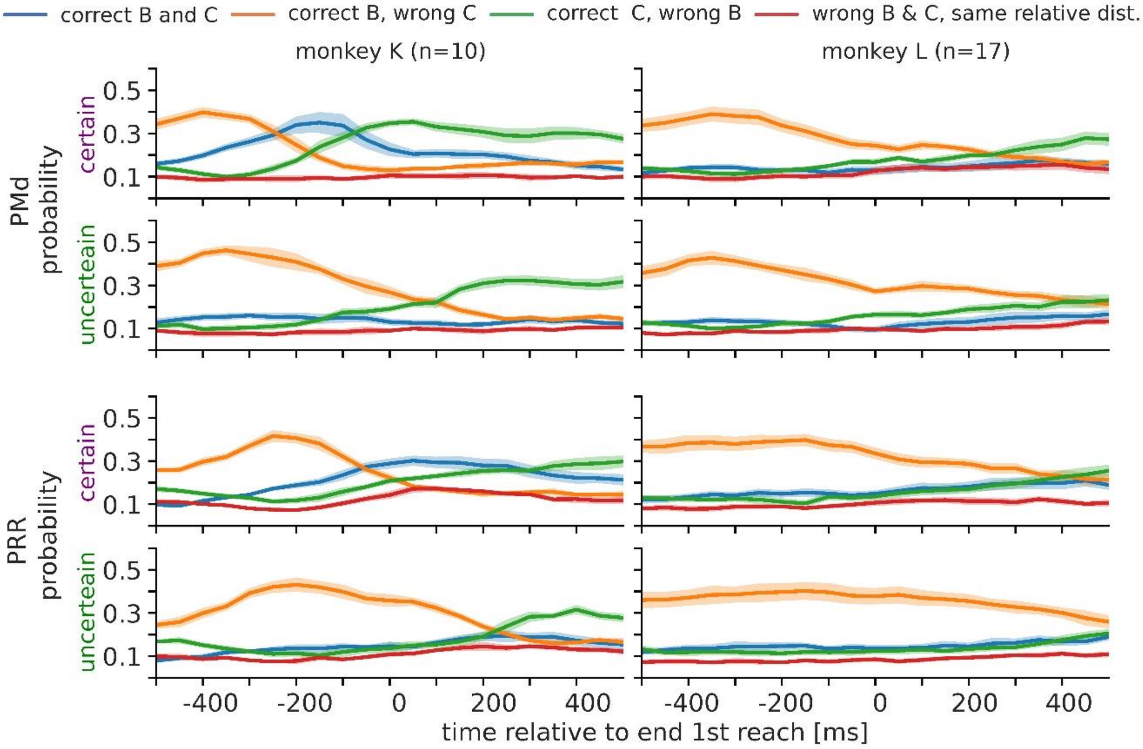


**Figure S3: Decoding reach endpoints versus directions.** Classification results for 2-step sequence over time. Curves represent mean and 95% confidence limits over sessions for the empirical probability of the following cases: (blue) correct prediction of target B and target C; (orange) correct prediction of target B, but not target C; (green) correct prediction of target C, but not target B; and (red) correct prediction of the relative horizontal distance between B and C, but wrong prediction of targets themselves. The latter is an estimate of reach direction as compared to endpoint classification.

**Supplement S3**: Information about the second reach (toward target C) could be neurally encoded either in terms of the target C location/identity (endpoint coding) or the relative movement between target B and C (direction coding). To test for these possibilities, we trained a decoder to classify the whole 2-step sequences (4 targets B x 4 targets C = 16 possible sequences) and analyzed the confusion of different sequences. If the planning areas encode direction, one should see increased confusion of the correct sequence with sequences that have the same relative horizontal offset between the B and C target. We would expect this around the time when the first reach ends and the monkey plans the second reach. Instead, if endpoint is encoded, one should see an increased confusion among targets B but correct target C (correct endpoint, while invariant with respect to starting position).

The latter is what we observe for both task conditions in both monkeys and brain areas (green curves in Supplementary Figure S3). We find that prior to the end of the first reach, mostly C targets are confused in wrong predictions (orange lines), while after the first reach, information about target B seems to be forgotten and only target C is correctly classified (green curves). An increase of confusions between sequences that have the same relative movement between B and C is not observable at this time (red curves), which supports the assumption that target C’s position or identity but not relative movement is predominantly encoded.

Correct predictions of the whole sequence are prominently observed only in the certain condition in monkey K. In particular, we observe a peak decodability in PMd around 150ms before the first reach ends and in PRR 100ms after the end of the first reach. In monkey L, the certain and uncertain condition exhibit comparable temporal evolution of the confusion patterns and only a slightly increased decodability of both targets after the end of the first reach, indicating that monkey L only ever plans the immediately pending next step.

*Additional Methods**:*** Sequence decoding was implemented using linear-kernel SVMs from scikit-learn 0.22.1 (one-versus-one decision function). Else, the data was treated as described for target C decoding in the main manuscript. For each session, the empirical probabilities of all matrix entries that fulfil the above specified conditions are summed and then mean and confidence limits are calculated for these values across different sessions.

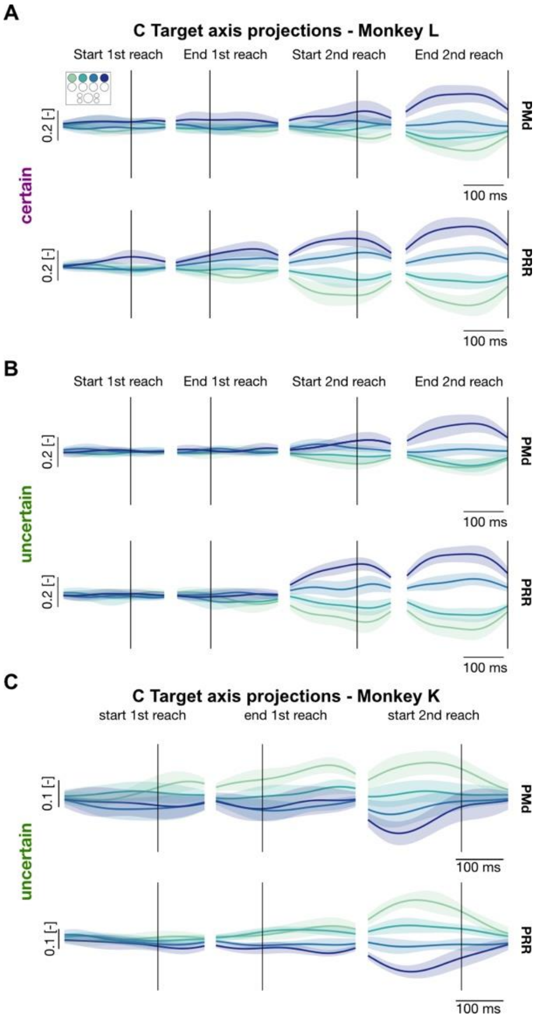



**Figure S4: Projections of neural states on C target axis. A.** Neural trajectories along C target axis in certain condition for PMd (top row) and PRR (bottom row) in monkey L. Vertical lines mark event of alignment. Color indicates different C target positions. Shaded areas represent 95% confidence intervals for the average across sessions (N=17). **B.** Same as **A.** but for uncertain condition. **C.** Same as **B.** but for monkey K (N=10).

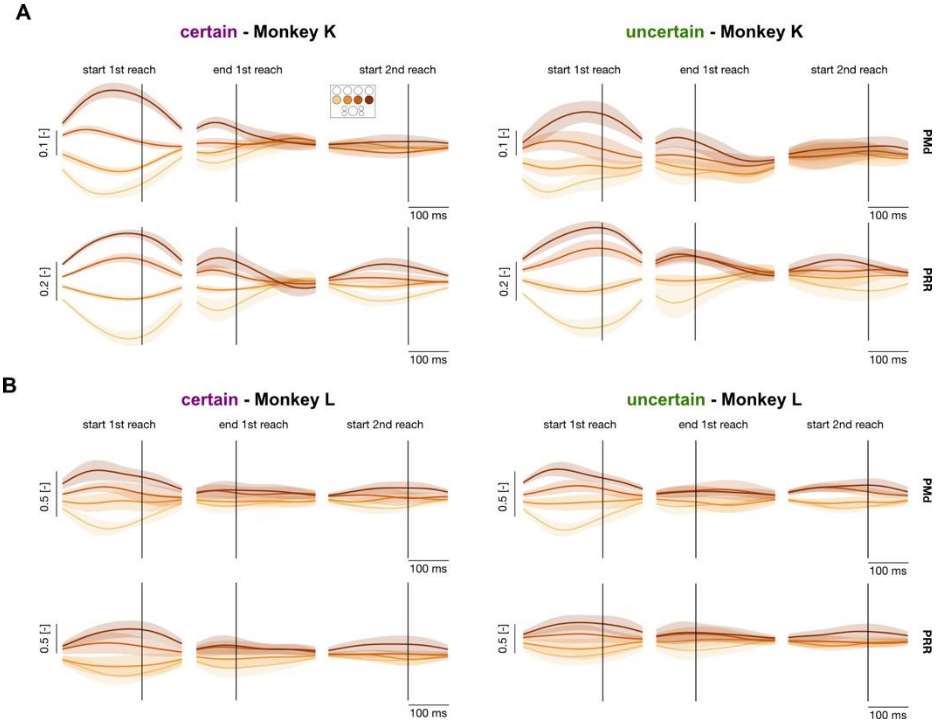


**Figure S5: Projections of neural states on B target axis. A.** Neural trajectories along B target axis in certain (left) and uncertain (right) condition for PMd (top row) and PRR (bottom row) in monkey K. Vertical lines mark event of alignment. Color indicates different B target positions. Shaded areas represent 95% confidence intervals for the average across sessions (N=10). **B.** Same as **A.** but for monkey L (N=17).

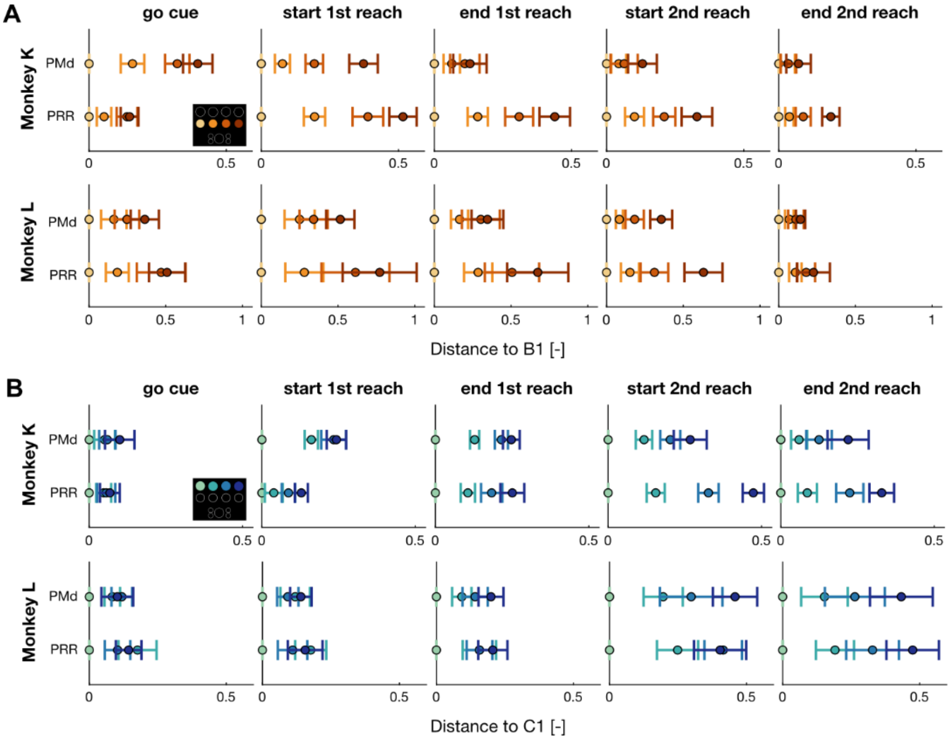


**Figure S6: Neural states along B and C target axes in the certain condition. A.** Euclidean distance of neural states from PMd and PRR corresponding to B2 through B4 compared to B1 along B target axis of monkey K (top row) and monkey L (bottom row). Different columns correspond to different time epochs. Large dots show time- and trial-averaged values across sessions. Small dots indicate individual sessions. Colors represent different B targets. **B.** Same as **A.** but for neural states corresponding to C2 through C4 compared to C1 along C target axis.

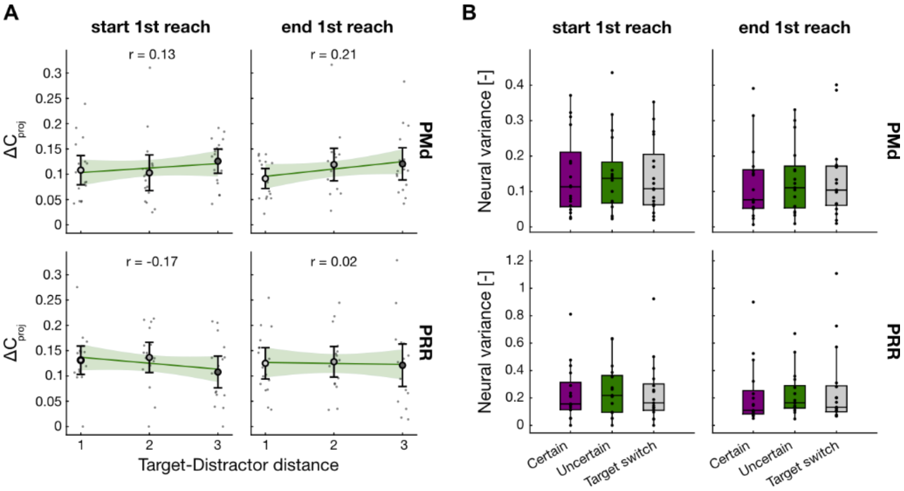



**Figure S7: Proactive planning of potential second reach targets of monkey L. A**. Distance between certain and uncertain neural states ($\Delta C_{proj}$) for different target-distractor distances for PMd (top row) and PRR (bottom row) at the start (left) and end (right) of the first reach. Large dots indicate session average and small dots individual sessions (N = 17). Color of large dots indicates target-distractor distance. Error bars depict 95% confidence intervals across sessions. Green lines show linear regression fit with shaded areas indicating 95% confidence intervals of that fit. $*p<0.05$, $**p<0.01$, and $***p<0.001$ for linear regression. **B.** Variance of neural states in uncertain trials with extreme target-distractor distance (green) compared to certain trials (purple) and simulated data in which each trial reflects exclusive planning for one or the other target (gray). Box plots indicate median and first and third quartiles across sessions (N = 17). Black dots and lines indicate session pairs.

**Supplementary Table S1: Summary of recording sessions.**

| Session | Monkey | Trials (certain) | Trials (uncertain) | SU/MU (PMd) | SU/MU (PRR) |
|---|---|---|---|---|---|
| 1 | K | 539 | 171 | 20 | 41 |
| 2 | K | 612 | 205 | 16 | 27 |
| 3 | K | 444 | 141 | 29 | 35 |
| 4 | K | 657 | 215 | 28 | 35 |
| 5 | K | 750 | 248 | 23 | 27 |
| 6 | K | 834 | 278 | 44 | 29 |
| 7 | K | 706 | 234 | 34 | 34 |
| 8 | K | 657 | 209 | 30 | 27 |
| 9 | K | 695 | 234 | 29 | 29 |
| 10 | K | 709 | 227 | 21 | 33 |
| 11 | L | 158 | 145 | 38 | 35 |
| 12 | L | 127 | 127 | 75 | 59 |
| 13 | L | 181 | 176 | 35 | 36 |
| 14 | L | 161 | 164 | 32 | 36 |
| 15 | L | 202 | 193 | 34 | 33 |
| 16 | L | 213 | 210 | 71 | 72 |
| 17 | L | 150 | 150 | 31 | 41 |
| 18 | L | 208 | 216 | 40 | 38 |
| 19 | L | 226 | 226 | 38 | 52 |
| 20 | L | 317 | 201 | 37 | 47 |
| 21 | L | 139 | 140 | 18 | 36 |
| 22 | L | 219 | 220 | 19 | 37 |
| 23 | L | 213 | 210 | 26 | 32 |
| 24 | L | 148 | 149 | 59 | 81 |
| 25 | L | 148 | 144 | 30 | 39 |
| 26 | L | 205 | 204 | 48 | 43 |
| 27 | L | 204 | 202 | 11 | 33 |

Sorted single-unit (SU) and multi-unit (MU) activity of PMd and PRR was included.

**Supplementary Table S2: Post-hoc results for decoding latencies** (Fig. 3E-F)**.**

| Input 1 | Input 2 | Difference | p | Lower CL | Upper CL |
|---|---|---|---|---|---|
| **Monkey K – certain** | | | | | |
| Eye | PRR | -70.0 | 0.527 | -189.48 | 49.48 |
| Eye | PMd | -220.0 | 0.000 | -339.48 | -100.51 |
| PRR | PMd | -150.0 | 0.025 | -287.97 | -12.02 |
| **Monkey K – uncertain** | | | | | |
| Eye | PRR | -17.5 | 0.998 | -136.98 | 101.98 |
| Eye | PMd | -167.5 | 0.001 | -286.98 | -48.01 |
| PRR | PMd | -150.0 | 0.025 | -287.97 | -12.02 |
| **Monkey L – certain** | | | | | |
| Eye | PRR | -99.11 | 0.569 | -274.22 | 75.99 |
| Eye | PMd | -80.0 | 0.779 | -258.04 | 98.04 |
| PRR | PMd | 19.11 | 0.999 | -165.77 | 204.01 |

Difference corresponds to mean value. Lower (2.5%) and upper (97.5%) confidence levels (CL).

**Supplementary Table S3: Post-hoc results for total distance along B target axis** (Fig. 5B)**.**

| Epoch 1 | Epoch 2 | Difference | Error | p | Lower CL | Upper CL |
|---|---|---|---|---|---|---|
| **Monkey K – PMd** | | | | | | |
| Go cue | start 1st reach | -0.0337 | 0.0502 | 0.958 | -0.203 | 0.135 |
| Go cue | end 1st reach | 0.438 | 0.0641 | 0.000545 | 0.222 | 0.653 |
| Go cue | start 2nd reach | 0.417 | 0.0574 | 0.000344 | 0.224 | 0.610 |
| Go cue | end 2nd reach | 0.523 | 0.0616 | 0.0001 | 0.316 | 0.730 |
| start 1st reach | end 1st reach | 0.472 | 0.0567 | 0.000119 | 0.281 | 0.662 |
| start 1st reach | start 2nd reach | 0.450 | 0.0501 | 6.38e-05 | 0.282 | 0.619 |
| start 1st reach | end 2nd reach | 0.556 | 0.045 | 4.49e-06 | 0.405 | 0.708 |
| end 1st reach | start 2nd reach | -0.0212 | 0.0738 | 0.998 | -0.269 | 0.227 |
| end 1st reach | end 2nd reach | 0.0847 | 0.0718 | 0.762 | -0.157 | 0.326 |
| start 2nd reach | end 2nd reach | 0.106 | 0.0228 | 0.00807 | 0.0292 | 0.183 |
| **Monkey K – PRR** | | | | | | |
| go cue | start 1st reach | -0.598 | 0.03 | 8.85e-08 | -0.699 | -0.497 |
| go cue | end 1st reach | -0.479 | 0.0311 | 6.83e-07 | -0.584 | -0.375 |
| go cue | start 2nd reach | -0.317 | 0.0419 | 0.000252 | -0.458 | -0.176 |
| go cue | end 2nd reach | -0.1 | 0.0424 | 0.21 | -0.243 | 0.0423 |
| start 1st reach | end 1st reach | 0.119 | 0.0379 | 0.069 | -0.00834 | 0.246 |
| start 1st reach | start 2nd reach | 0.281 | 0.0369 | 0.000236 | 0.157 | 0.405 |
| start 1st reach | end 2nd reach | 0.498 | 0.0435 | 8.55e-06 | 0.352 | 0.644 |
| end 1st reach | start 2nd reach | 0.162 | 0.0553 | 0.0933 | -0.0236 | 0.348 |
| end 1st reach | end 2nd reach | 0.379 | 0.0539 | 0.000439 | 0.198 | 0.56 |
| start 2nd reach | end 2nd reach | 0.217 | 0.031 | 0.000453 | 0.113 | 0.321 |
| **Monkey L – PMd** | | | | | | |
| go cue | start 1st reach | -0.215 | 0.0709 | 0.0525 | -0.432 | 0.00183 |
| go cue | end 1st reach | 0.0367 | 0.151 | 0.999 | -0.426 | 0.499 |
| go cue | start 2nd reach | -0.0648 | 0.083 | 0.933 | -0.319 | 0.189 |
| go cue | end 2nd reach | 0.351 | 0.0926 | 0.0121 | 0.0669 | 0.634 |
| start 1st reach | end 1st reach | 0.252 | 0.151 | 0.48 | -0.211 | 0.715 |
| start 1st reach | start 2nd reach | 0.151 | 0.0835 | 0.405 | -0.105 | 0.406 |
| start 1st reach | end 2nd reach | 0.566 | 0.105 | 0.000483 | 0.245 | 0.887 |
| end 1st reach | start 2nd reach | -0.101 | 0.129 | 0.932 | -0.498 | 0.295 |
| end 1st reach | end 2nd reach | 0.314 | 0.0985 | 0.0393 | 0.0123 | 0.616 |
| start 2nd reach | end 2nd reach | 0.415 | 0.0731 | 0.000284 | 0.192 | 0.639 |
| **Monkey L – PRR** | | | | | | |
| go cue | start 1st reach | -0.431 | 0.191 | 0.209 | -1.01 | 0.153 |
| go cue | end 1st reach | -0.231 | 0.11 | 0.271 | -0.569 | 0.107 |
| go cue | start 2nd reach | -0.279 | 0.152 | 0.389 | -0.744 | 0.187 |
| go cue | end 2nd reach | 0.488 | 0.16 | 0.0507 | -0.00115 | 0.976 |
| start 1st reach | end 1st reach | 0.2 | 0.215 | 0.881 | -0.459 | 0.859 |
| start 1st reach | start 2nd reach | 0.152 | 0.253 | 0.973 | -0.624 | 0.928 |
| start 1st reach | end 2nd reach | 0.918 | 0.239 | 0.0109 | 0.165 | 0.186 |
| end 1st reach | start 2nd reach | -0.0479 | 0.238 | 1 | -0.778 | 0.682 |
| end 1st reach | end 2nd reach | 0.718 | 0.225 | 0.0392 | 0.0285 | 1.41 |
| start 2nd reach | end 2nd reach | 0.766 | 0.0835 | 8.02e-07 | 0.511 | 1.02 |

Difference corresponds to mean value. Error for standard error. Lower (2.5%) and upper (97.5%) confidence levels (CL).

**Supplementary Table S4: Post-hoc results for total distance along C target axis** (Fig. 5C)**.**

| Epoch 1 | Epoch 2 | Difference | Error | p | Lower CL | Upper CL |
| --- | --- | --- | --- | --- | --- | --- |
| **Monkey K – PMd** | | | | | | |
| go cue | start 1st reach | -0.175 | 0.0401 | 0.0116 | -0.31 | -0.0408 |
| go cue | end 1st reach | -0.218 | 0.0415 | 0.00359 | -0.357 | -0.0785 |
| go cue | start 2nd reach | -0.269 | 0.0718 | 0.0284 | -0.51 | -0.0278 |
| go cue | end 2nd reach | -0.231 | 0.0777 | 0.0889 | -0.492 | 0.0306 |
| start 1st reach | end 1st reach | -0.0426 | 0.0315 | 0.671 | -0.149 | 0.0635 |
| start 1st reach | start 2nd reach | -0.0937 | 0.0577 | 0.519 | -0.288 | 0.1 |
| start 1st reach | end 2nd reach | -0.0553 | 0.0684 | 0.922 | -0.285 | 0.175 |
| end 1st reach | start 2nd reach | -0.0511 | 0.0429 | 0.756 | -0.195 | 0.0931 |
| end 1st reach | end 2nd reach | -0.0127 | 0.0526 | 0.999 | -0.19 | 0.164 |
| start 2nd reach | end 2nd reach | 0.0384 | 0.028 | 0.658 | -0.0557 | 0.133 |
| **Monkey K – PRR** | | | | | | |
| go cue | start 1st reach | -0.131 | 0.0346 | 0.0274 | -0.247 | -0.0143 |
| go cue | end 1st reach | -0.308 | 0.0323 | 3.93e-05 | -0.416 | -0.199 |
| go cue | start 2nd reach | -0.703 | 0.0421 | 3.48e-07 | -0.845 | -0.562 |
| go cue | end 2nd reach | -0.484 | 0.0409 | 6.59e-06 | -0.621 | -0.346 |
| start 1st reach | end 1st reach | -0.177 | 0.0161 | 1.19e-05 | -0.231 | -0.123 |
| start 1st reach | start 2nd reach | -0.573 | 0.0184 | 2.27e-08 | -0.635 | -0.511 |
| start 1st reach | end 2nd reach | -0.353 | 0.024 | 1.02e-06 | -0.434 | -0.272 |
| end 1st reach | start 2nd reach | -0.396 | 0.0294 | 2.18e-06 | -0.495 | -0.297 |
| end 1st reach | end 2nd reach | -0.176 | 0.0306 | 0.00192 | -0.279 | -0.0731 |
| start 2nd reach | end 2nd reach | 0.22 | 0.0148 | 9.17e-07 | 0.17 | 0.269 |
| **Monkey L – PMd** | | | | | | |
| go cue | start 1st reach | -0.0404 | 0.0764 | 0.983 | -0.275 | 0.194 |
| go cue | end 1st reach | -0.185 | 0.0633 | 0.065 | -0.379 | 0.00881 |
| go cue | start 2nd reach | -0.6 | 0.0799 | 1.1e-05 | -0.844 | -0.355 |
| go cue | end 2nd reach | -0.592 | 0.119 | 0.00111 | -0.957 | -0.228 |
| start 1st reach | end 1st reach | -0.145 | 0.0504 | 0.0721 | -0.299 | 0.00981 |
| start 1st reach | start 2nd reach | -0.559 | 0.0637 | 1.47e-06 | -0.754 | -0.364 |
| start 1st reach | end 2nd reach | -0.552 | 0.111 | 0.00116 | -0.893 | -0.211 |
| end 1st reach | start 2nd reach | -0.415 | 0.0569 | 1.59e-05 | -0.589 | -0.24 |
| end 1st reach | end 2nd reach | -0.407 | 0.111 | 0.0154 | -0.748 | -0.067 |
| start 2nd reach | end 2nd reach | 0.00716 | 0.11 | 1 | -0.33 | 0.345 |
| **Monkey L – PRR** | | | | | | |
| go cue | start 1st reach | -0.0243 | 0.0767 | 0.998 | -0.259 | 0.211 |
| go cue | end 1st reach | -0.143 | 0.0915 | 0.539 | -0.423 | 0.137 |
| go cue | start 2nd reach | -0.448 | 0.109 | 0.0065 | -0.783 | -0.113 |
| go cue | end 2nd reach | -0.647 | 0.0999 | 6.59e-05 | -0.952 | -0.341 |
| start 1st reach | end 1st reach | -0.119 | 0.0782 | 0.565 | -0.358 | 0.121 |
| start 1st reach | start 2nd reach | -0.423 | 0.117 | 0.0171 | -0.783 | -0.0644 |
| start 1st reach | end 2nd reach | -0.622 | 0.088 | 2.31e-05 | -0.892 | -0.353 |
| end 1st reach | start 2nd reach | -0.305 | 0.0756 | 0.00746 | -0.536 | -0.0729 |
| end 1st reach | end 2nd reach | -0.503 | 0.0905 | 0.000358 | -0.781 | -0.226 |
| start 2nd reach | end 2nd reach | -0.199 | 0.109 | 0.39 | -0.531 | 0.134 |

Difference corresponds to mean value. Error for standard error. Lower (2.5%) and upper (97.5%) confidence levels (CL).

**Supplementary Table S5: Post-hoc results for neural variance** (Fig. 6E)**.**

| Group 1 | Group 2 | Difference | Error | p | Lower CL | Upper CL |
|---|---|---|---|---|---|---|
| **Monkey K – PMd – start of 1st reach** | | | | | | |
| Certain | Uncertain | 0.0203 | 0.00645 | 0.03 | 0.00234 | 0.0383 |
| Certain | Target switch | -0.0207 | 0.00177 | 2.58e-06 | -0.0256 | -0.0158 |
| Uncertain | Target switch | -0.0411 | 0.00657 | 0.0004 | -0.0594 | -0.0228 |
| **Monkey K – PMd – end of 1st reach** | | | | | | |
| Certain | Uncertain | 0.0116 | 0.00847 | 0.40 | -0.0120 | 0.0353 |
| Certain | Target switch | -0.0207 | 0.00206 | 9.11e-06 | -0.0264 | -0.0149 |
| Uncertain | Target switch | -0.0323 | 0.00860 | 0.01 | -0.0563 | -0.00829 |

Difference corresponds to mean value. Error for standard error. Lower (2.5%) and upper (97.5%) confidence levels (CL).
